# Benzoic and terephthalic acids recruit Bacillus subtilis to colonize roots and enhance grapevine salt tolerance

**DOI:** 10.64898/2026.12.15.774092

**Authors:** Pengyue Xu, Xuanyu Xu, Xiangrui Wang, Xiaoke Li, Wenqiang Yin, Jia Liu, Qinghua Sun, Zhen Gao, Yuanpeng Du

## Abstract

Plant growth-promoting bacteria (PGPB) confer abiotic stress resilience in plants, yet how grapevines recruit salt-tolerant PGPB through root exudates under salinity and their regulatory crosstalk remain poorly defined. Here, we isolated *Bacillus subtilis* stb1 from vineyard saline-alkali soil and verified its capacity to boost salt tolerance in grapevine. Multi-omics analyses revealed that stb1 remodels grapevine amino acid synthesis and nitrogen metabolism under salt stress: glutamine synthetase gene *GS* was strongly induced, while oxidative stress gene *OS3* was repressed. Functional assays in *Arabidopsis* and grapevine confirmed *GS* promotes proline and amino acid accumulation to reinforce salt tolerance, whereas *OS3* drives ROS production and disrupts redox homeostasis as a negative regulator. Root exudate profiling coupled with swarming motility and chemotaxis assays pinpointed benzoic and terephthalic acids as key signals selectively recruiting stb1. Exogenous supplementation validated that these two metabolites facilitate robust root colonization of stb1 and enhance salt tolerance. Collectively, our findings uncover a mechanism wherein grapevines deploy root-exuded benzoic and terephthalic acids to recruit stb1. Colonized stb1 tunes *GS* and *OS3* expression to reprogram amino acid synthesis and redox homeostasis, ultimately conferring salt tolerance. This work advances our understanding of grapevine–Bacillus interactions and offers strategies for grape salt tolerance improvement.

## Introduction

Soil salinization is one of the major abiotic stresses facing global agricultural production, severely constraining crop growth, development, and yield formation [1]. Grapevine (*Vitis vinifera* L.), as a widely cultivated perennial fruit tree worldwide, is relatively sensitive to saline-alkali stress. In China, large areas of grapevine cultivation are distributed across northern and coastal saline-alkali regions. Excessive soluble salts in the soil not only affect the normal physiological metabolism of grapevine but also lead to a decline in fruit quality, becoming a core limiting factor for the sustainable development of the industry [2]. The mechanisms by which salt stress damages plants are complex and diverse, primarily encompassing three aspects: ion toxicity, osmotic stress, and oxidative damage [3]. High concentrations of Na and Cl disrupt the ionic balance of K, Ca², and other ions in plants, damaging enzyme active centers and membrane system structures. Meanwhile, osmotic stress induced by salinity leads to impaired water uptake, stomatal closure, and reduced photosynthetic rates. More critically, salt stress triggers the massive accumulation of reactive oxygen species (ROS), which attack biological macromolecules such as proteins, lipids, and nucleic acids, causing irreversible oxidative damage [4,5]. In response to the multiple damages caused by salt stress, plants have evolved complex defense mechanisms, including ion compartmentalization, accumulation of osmotic adjustment substances, and activation of antioxidant systems [6]. However, traditional breeding and genetic engineering approaches have made slow progress in improving salt tolerance in grapevine, and there is an urgent need to explore novel, green, and efficient stress-resistance strategies.

Plant growth-promoting bacteria (PGPB) are a class of beneficial bacteria that colonize the plant rhizosphere or interior and can promote plant growth and enhance stress tolerance through multiple mechanisms, primarily including genera such as *Bacillus* and *Pseudomonas*. Studies have shown that PGPB can alleviate salt stress damage by regulating host plant hormone levels, antioxidant enzyme systems, and Na /K homeostasis [7–8]. For example, *Bacillus subtilis* GB03 can induce *HKT1* gene expression in Arabidopsis thaliana, promoting Na efflux and thereby mitigating salt damage [9]; *Pseudomonas putida* UW4 reduces ethylene levels through ACC deaminase activity, alleviating the inhibition of tomato growth under salt stress [10]. Therefore, screening highly efficient salt-tolerant PGPB and systematically elucidating their interaction mechanisms with plants has become a research hotspot for green cultivation of crops in saline-alkali soils.

Effective colonization of PGPB in the rhizosphere is a prerequisite for their growth-promoting functions, and stable rhizosphere colonization serves as the foundation for the functional expression of plant growth-promoting bacteria. The rhizosphere colonization process is comprehensively influenced by the motility, chemotaxis, and biofilm formation capacity of the bacterial strain, as well as rhizosphere microenvironmental factors [11]. Furthermore, root exudates, as important information and material carriers between plants and soil microorganisms, play a critical role in regulating the structure and function of rhizosphere microbial communities [12]. Under salt stress conditions, the composition and content of plant root exudates undergo significant changes, with certain metabolites being specifically induced or suppressed, thereby altering the rhizosphere environment [13]. These exudates not only provide carbon sources and energy for microorganisms but also serve as chemical signaling molecules that attract or repel specific microbial taxa. Previous studies have shown that malic acid can recruit the beneficial biocontrol bacterium *Bacillus subtilis* FB17 to colonize the rhizosphere of Arabidopsis thaliana [14]; citric acid in rice root exudates can recruit the growth-promoting bacterium *Bacillus altitudinis* LZP02 to colonize the rice rhizosphere and enhance the chemotactic motility and biofilm synthesis capacity of the strain [15]; and tryptophan in cucumber root exudates can recruit the biocontrol bacterium *Bacillus amyloliquefaciens* SQR9 to colonize the cucumber rhizosphere and promote root surface attachment and biofilm formation [16]. This phenomenon, in which plants “actively recruit” beneficial bacteria through root exudates to cope with stress, is vividly referred to as the “cry for help” response [17]. However, the identification of salt-tolerant PGPB in grapevine, as well as the recruitment and colonization of PGPB by grapevine root exudates under salt stress, still lack systematic investigation.

At the molecular regulatory level, plant responses to salt stress involve extensive transcriptional reprogramming of a large number of genes. Among these, nitrogen metabolism-related genes play important roles in stress responses. Glutamine synthetase (*GS*) is a core enzyme in plant nitrogen metabolism, converting inorganic ammonium into glutamine through the GS-GOGAT cycle, and is key to ammonium assimilation and nitrogen remobilization. Glutamine, as an amino donor, supports the biosynthesis of all amino acids and nitrogen-containing compounds in plants [18]. Studies have shown that *GS* gene expression is significantly regulated by salt stress, and its encoded protein participates in supplying precursors for the synthesis of osmotic protectants such as proline and polyamines, thereby affecting the osmotic adjustment capacity of plants [19]. In addition, members of the oxidative stress protein (OS) family play important functions in ROS scavenging and maintenance of redox homeostasis. The ROS burst triggered by salt stress activates or suppresses a series of oxidative stress-related genes, modulating the antioxidant defense capacity of plants [20]. Although the functions of *GS* and *OS* have been extensively reported in model plants, whether these two gene families are involved in PGPB-mediated salt tolerance regulatory networks in grapevine remains unclear.

This study aimed to identify salt-tolerant PGPB in grapevine, elucidate the grapevine metabolic pathways and related molecular targets affected by these bacteria, and screen for key signaling molecules involved in the mutual recognition and recruitment between grapevine and salt-tolerant bacteria. Accordingly, we identified *Bacillus subtilis* stb1, which promotes grapevine growth and enhances salt tolerance. Integrated transcriptomic and metabolomic analyses, combined with gene transformation, demonstrated that stb1 significantly upregulates *GS*, inducing proline and total amino acid accumulation under salt stress, and suppresses the expression of the negative regulator *OS3*, modulating ROS homeostasis, ultimately enhancing salt stress resistance in grapevine. Meanwhile, we screened grapevine root exudates and identified benzoic acid and terephthalic acid as compounds capable of recruiting stb1 for colonization, thereby enabling its functional effects. These findings reveal, for the first time, the salt stress regulatory network mediated by the interaction between grapevine and *Bacillus subtilis* stb1, providing new insights and actionable scientific strategies for grapevine cultivation and research in saline-alkali soils.

## Materials and Methods

### Plant Materials and Treatments

The saline soil samples used in this study were collected from a grapevine plantation in Weifang Binhai, Shandong Province, China (119°10′32.977″ E, 36°53′29.072″ N) for the isolation and screening of salt-tolerant plant growth-promoting bacteria (PGPB). The target strain stb1 was isolated from the aforementioned saline soil and preserved in 80% glycerol stocks at −80 °C for subsequent use. Potted grapevine seedlings were used for salt tolerance functional verification, while grapevine calli and cuttings were used for homologous gene transformation. All plant materials were cultivated uniformly in an artificial climate chamber under the following conditions: temperature 25 ± 2 °C, photoperiod 16 h light/8 h dark, light intensity 200 μmol·m ²·s ¹, and relative humidity 60%–70%. One-year-old grapevine branches used for Agrobacterium-mediated genetic transformation were stored in sand at low temperature during winter, and single-bud stem segments were excised in spring for subsequent transformation experiments.

### Isolation and Screening of Salt-Tolerant Growth-Promoting Strains

Ten grams of fresh saline grapevine soil were weighed and added to 90 mL of sterile physiological saline, followed by shaking at 28 °C and 180 r·min ¹ for 30 min. After standing, the soil suspension was subjected to gradient dilution (10 ¹–10). Aliquots of 100 μL from each dilution gradient were spread onto LB solid medium plates and incubated at 28 for 48 h. Single colonies with distinct morphological characteristics were picked and streaked for purification to obtain pure cultures.

Following the method of Liu Binghua et al. [21]: the purified single strains were spot-inoculated onto LB-aniline blue selective medium, and the size of the blue halo around the colonies was used as a preliminary criterion for extracellular polysaccharide (EPS) secretion capacity to screen candidate strains with high EPS production. The candidate strains obtained from preliminary screening were inoculated into LB liquid medium containing 8‰ NaCl, and growth curves were measured to screen for the strain stb1, which exhibited the most prominent growth advantage under high-salt conditions. Growth-promoting-related phenotypic assays were further conducted on stb1: biofilm formation capacity was assessed using Congo red agar medium, potassium-solubilizing capacity was determined using potassium bacteria selective medium, phosphate-solubilizing capacity was measured using NBRIP medium, and siderophore production capacity was detected using CAS agar plates.

### Salt Stress Pot Experiment and Exogenous Root Exudate Supplementation Assay

Grapevine potted seedlings with uniform growth status and 4–5 functional true leaves were selected and pre-cultivated for 25 d before stress treatment. A 150 mM·L ¹ NaCl salt stress treatment was applied. Five treatments were established: CK (irrigated with deionized water); S (irrigated with 150 mmol·L ¹ salt solution); S+stb1 (irrigated with salt solution + stb1 suspension); S+stb1+B (irrigated with salt solution + stb1 + 100 μmol·L ¹ benzoic acid); and S+stb1+T (irrigated with salt solution + stb1 + 100 μmol·L ¹ terephthalic acid). The salt solution was applied once every 3 d for a total of 4 applications. Trays were placed beneath the pots to collect leaked nutrient solution, which was re-irrigated back into the pots to maintain stable salt ion concentrations within the pots. Preparation of stb1 suspension: stb1 was inoculated into LB liquid medium and cultured with shaking at 28 °C until OD ≈ 0.8. Cells were collected by centrifugation at 5000 r·min ¹ for 10 min, resuspended in sterile deionized water, and adjusted to OD ≈ 0.6. Each pot was irrigated with 200 mL of the bacterial suspension, while the blank control group was irrigated with an equal volume of sterile deionized water. Six biological replicates were set for each treatment.

### Determination of Growth, Physiological, and Biochemical Parameters

After the salt stress treatment, grapevine plants were separated into aboveground and belowground parts, and their fresh weights were measured separately. The samples were then placed in an oven at 105 °C for 30 min to terminate enzymatic activity, and dried at 80°C to constant weight for dry weight determination. Stem height was measured as the vertical distance from the plant base to the apical growing point.

Chlorophyll content was determined using the 95% ethanol extraction method [22]. Absorbance values were measured at 470 nm, 649 nm, and 665 nm, and the contents of chlorophyll a (Ca) and chlorophyll b (Cb) were calculated. Chlorophyll content (mg/g) = (Ca + Cb)×V×r /1000m. Chlorophyll fluorescence parameters were measured according to the method of Li et al. [23]. Fv, Fm, and Fv/Fm were determined using an FMS-2 pulse-modulated fluorometer after 20 min of dark adaptation of the leaves. Malondialdehyde (MDA) content was determined by the thiobarbituric acid method [24], with absorbance values measured at 450 nm, 532 nm, and 600 nm to calculate MDA content. Proline (Pro) content was determined using the acidic ninhydrin colorimetric method [25]. Root activity was measured using the triphenyl tetrazolium chloride (TTC) reduction method [26]. Total amino acid content (total free amino acids were measured in this study) was determined using the ninhydrin colorimetric method [27], with absorbance measured at 568 nm and leucine used to construct the standard curve. Superoxide anion (O) was determined by the hydroxylamine oxidation method [28]. Hydrogen peroxide (H O) was determined by the titanium sulfate precipitation method [29]. The glutathione (GSH/GSSG) ratio was detected using the DTNB colorimetric method [30]. Dried and ground samples were digested with nitric acid, and Na and K contents were determined using an atomic absorption spectrophotometer to calculate the Na /K ratio.

### Transcriptomic and Metabolomic Analyses

Transcriptomic and metabolomic analyses of plant samples: Total RNA was extracted from grapevine samples, and cDNA libraries were constructed after quality control. High-throughput sequencing was performed on the Illumina platform. After filtering and quality control of the raw sequencing data, reads were aligned to the grapevine reference genome PN40024 using HISAT2 software. Differentially expressed genes (DEGs) were screened using the DESeq2 package with the thresholds of |log FC| ≥ 1 and FDR < 0.05, and KEGG pathway enrichment analysis was performed on the DEGs. Metabolomic detection was completed using the UPLC-MS/MS platform. Raw data were subjected to multivariate statistical analysis using OPLS-DA, and differential metabolites were screened with the criteria of VIP ≥ 1 and |log FC| ≥ 1. Metabolite pathway annotation was performed based on the KEGG database.

Analysis of plant root exudates: Hydroponically cultured grapevine seedlings of ‘1103P’ and ‘Beta’ previously screened in our laboratory were used as materials. A 0 mM·L ¹ NaCl control and a 150 mM·L ¹ NaCl salt stress treatment were established. The hydroponic culture solutions were collected, and root exudates were enriched using solid-phase extraction cartridges. After concentration by rotary evaporation, untargeted metabolomic detection was performed using UPLC-MS/MS.

### Heterologous Transformation in Arabidopsis thaliana and Homologous Transformation in Grapevine Calli and Cuttings

The coding sequences of grapevine *GS* and *OS3* were cloned and ligated into the plant expression vector pHB-GFP. For the virus-induced gene silencing (VIGS) system, following the method of Liu et al. [31], *GS* and *OS3* were constructed into the pTRV2 vector, with pTRV1 as the helper vector. Genetic transformation at the grapevine plant level was performed using the Agrobacterium rhizogenes MSU440-mediated hairy root transformation system [32]. The brief procedure was as follows: the recombinant plasmids GS-pHB-GFP, OS3-pHB-GFP, GS-pTRV2, OS3-pTRV2, and pTRV1 were separately introduced into MSU440. Grapevine stem segments containing buds were soaked overnight in bacterial suspensions harboring the recombinant plasmids of the target genes, with pTRV1 and pTRV2 bacterial suspensions mixed at a 1:1 ratio for soaking. Subsequently, sand culture cuttings were performed. After rooting, positive transgenic roots were identified by PCR, and the positive plants were finally transplanted into individual pots for cultivation and used for subsequent analyses. Stable transformation of grapevine calli was mediated by Agrobacterium tumefaciens LBA4404. Arabidopsis thaliana transformation was performed using the Agrobacterium tumefaciens GV3101-mediated floral dip method and leaf disc method. The obtained transgenic lines were self-pollinated and screened to homozygosity before being used for experiments.

### Effects of Root Exudates on *Bacillus subtilis* stb1

#### Swarming Motility Assay

Following the method of Adler et al. [33], LB semi-solid medium (agar content 0.3%) supplemented with 100 μmol·L ¹ root exudates was prepared. A stb1 bacterial suspension (OD = 0.8) was prepared, and 10 μL of the bacterial suspension was dropped onto the center of a 90 mm plate. The plates were incubated at 37°C for 24 h, and the colony spreading diameter was measured to characterize the swarming motility of the strain. Semi-solid medium without root exudates was used as the blank control.

### Determination of Strain Growth

Different root exudates at 100 μmol·L ¹ were added to LB liquid medium, and stb1 bacterial suspension was inoculated with an initial OD adjusted to 0.2, followed by shaking culture at 28 °C and 180 r·min ¹. OD values were measured at 0, 12, 24, 36, and 48 h to plot the strain growth curve. Three biological replicates were performed for each group.

### Biofilm Formation Assay

Following the method of Liu et al. with slight modifications [34], 300 μL of LB liquid medium, 100 μL of root exudate solution, and 100 μL of stb1 bacterial suspension (OD = 0.6) were thoroughly mixed and statically cultured at 30 °C for 48 h. The bacterial suspension was discarded, and the wells were stained with crystal violet for 15 min, thoroughly rinsed with sterile water, and the bound crystal violet was eluted with dimethyl sulfoxide. The absorbance at OD was measured to evaluate biofilm formation, with LB liquid medium as the blank control. Three biological replicates were performed for each group.

### Capillary Chemotaxis Assay

Following the method of Zhang et al. [35], stb1 was inoculated into M9 minimal medium supplemented with 1% glucose and cultured to OD ≈ 0.4. Bacterial cells were collected by centrifugation, washed twice, and resuspended in chemotaxis buffer (30 mM K HPO, 19 mM KH PO, 20 μM EDTA, 0.05% (v/v) glycerol, pH 7.0), with the bacterial suspension diluted to OD = 0.1. An aliquot of 200 μL of the bacterial suspension was added to the wells of a 96-well plate. A 1 mL syringe was filled with 100 μL of chemotaxis buffer containing 100 μmol·L ¹ root exudates, and the syringe needle was immersed into the bacterial suspension, followed by incubation at 28 °C for 30 min. The syringe was then removed, and the bacterial suspension inside the needle was rinsed with sterile water. After gradient dilution, 5μL of the bacterial suspension was spot-inoculated onto LB solid plates and cultured at 28°C for 48 h. Chemotaxis buffer without root exudates was used as the blank control. Three biological replicates were performed for each group.

### Construction of GFP-Labeled stb1 Strain and Microscopic Observation of Root Colonization

Preparation of competent stb1 cells: Pre-cultured stb1 was transferred into fresh LB liquid medium at a volume ratio of 1:100 and cultured with shaking at 28 °C until OD = 0.5. An aliquot of 1 mL of the bacterial suspension was centrifuged at 4 °C and 5000 rpm for 10 min to collect the pellet. One milliliter of pre-chilled sterile water was added to resuspend the pelleted cells, followed by centrifugation at 4 °C and 5000 rpm for 10 min. The cells were resuspended in 1 mL of pre-chilled 10% glycerol and stored at −80 °C for subsequent use.

Electroporation of competent stb1 cells: Five microliters of the GFP-tagged plasmid were added to 100μL of competent cells and gently mixed by pipetting. The mixture was then transferred into a pre-chilled electroporation cuvette and incubated on ice for 10 min, followed by electroporation at a voltage of 2.5kV. The cells were resuspended in 500 μL of LB medium and transferred to a new centrifuge tube, followed by shaking culture at 28 °C for 1 h. The bacterial suspension was evenly spread onto solid LB medium containing antibiotics. Positive single colonies were identified by PCR and used for subsequent experiments. Grapevine plants were cultivated in sterilized soil for 20 d and root-irrigated with the GFP-labeled stb1 strain. After 48 h of treatment, intact grapevine roots were collected, and root fluorescence was observed using a laser confocal microscope LSM 880. The intensity of fluorescence represented the extent of bacterial colonization.

### Statistical Analysis

All results were based on the mean values of three parallel experiments and are presented as mean ± standard deviation (mean ± SD). Statistical analysis was performed using Duncan’s new multiple range test, and significance was indicated by letters a, b, c, etc. Different lowercase letters in the figures indicate significant differences (P < 0.05). A phylogenetic tree was constructed using MEGA 5.0, and figures were generated using Origin 2021 software. The coding sequences of *GS* and *OS3* and the corresponding primer designs are shown in Supplementary Fig 7.

## Results

### Screening and Identification of Salt-Tolerant *Bacillus subtilis* stb1

We previously isolated several salt-tolerant strains from saline-alkaline soils of vineyards in the coastal region of Weifang, Shandong Province, China. These strains were cultured on LB-aniline blue medium, and bacterial extracellular polysaccharide secretion was used as an important indicator for screening salt-tolerant functional strains. Through observation, four dominant strains were screened (Fig. 1A), and their EPS production was measured (Fig. 1B). The four screened strains were further subjected to secondary selection on high-salt medium (5% NaCl), and the strain with the best growth, stb1, was selected as the target strain (Fig. 1C). The spot inoculation assay with serial dilutions revealed that stb1 could tolerate up to 6% NaCl, whereas no visible colony growth was observed at 10% NaCl. With the increase in NaCl concentration, the strain suffered progressively aggravated growth inhibition, accompanied by reduced colony size and the appearance of wrinkled stress-adaptive colony morphology (Supplementary Fig 4). After determining the 16S rRNA sequence of stb1 and comparing it against the NCBI database, it was preliminarily identified as belonging to the genus *Bacillus*. Phylogenetic tree analysis with other *Bacillus subtilis* strains revealed that stb1 clustered in the same branch as *Bacillus subtilis* (strain STC12) and *Bacillus subtilis* (strain CM-A10) (Fig. 1D). Therefore, stb1 was identified as *Bacillus subtilis*. The growth curve of stb1 based on OD is shown in Supplementary Fig 2. Its colonies were slightly yellow, circular, with a rough surface and opaque appearance (Fig. 1E). The microscopic observation showed that stb1 was Gram-positive and rod-shaped (Fig. 1F). This is consistent with the characteristics of *Bacillus subtilis*. Furthermore, functional screening revealed that *Bacillus subtilis* stb1 possesses multiple plant growth-promoting functions, including biofilm formation, potassium solubilization, phosphate solubilization, and siderophore production, among which biofilm formation is a key prerequisite for stb1 to achieve root colonization (Fig. 1G). Some extracellular hydrolases and ACC deaminase-related plant-growth-promoting traits of stb1 are shown in Supplementary Fig 3. In summary, given its excellent salt tolerance and growth-promoting functions, stb1 was selected for subsequent research.

**Fig. 1.**
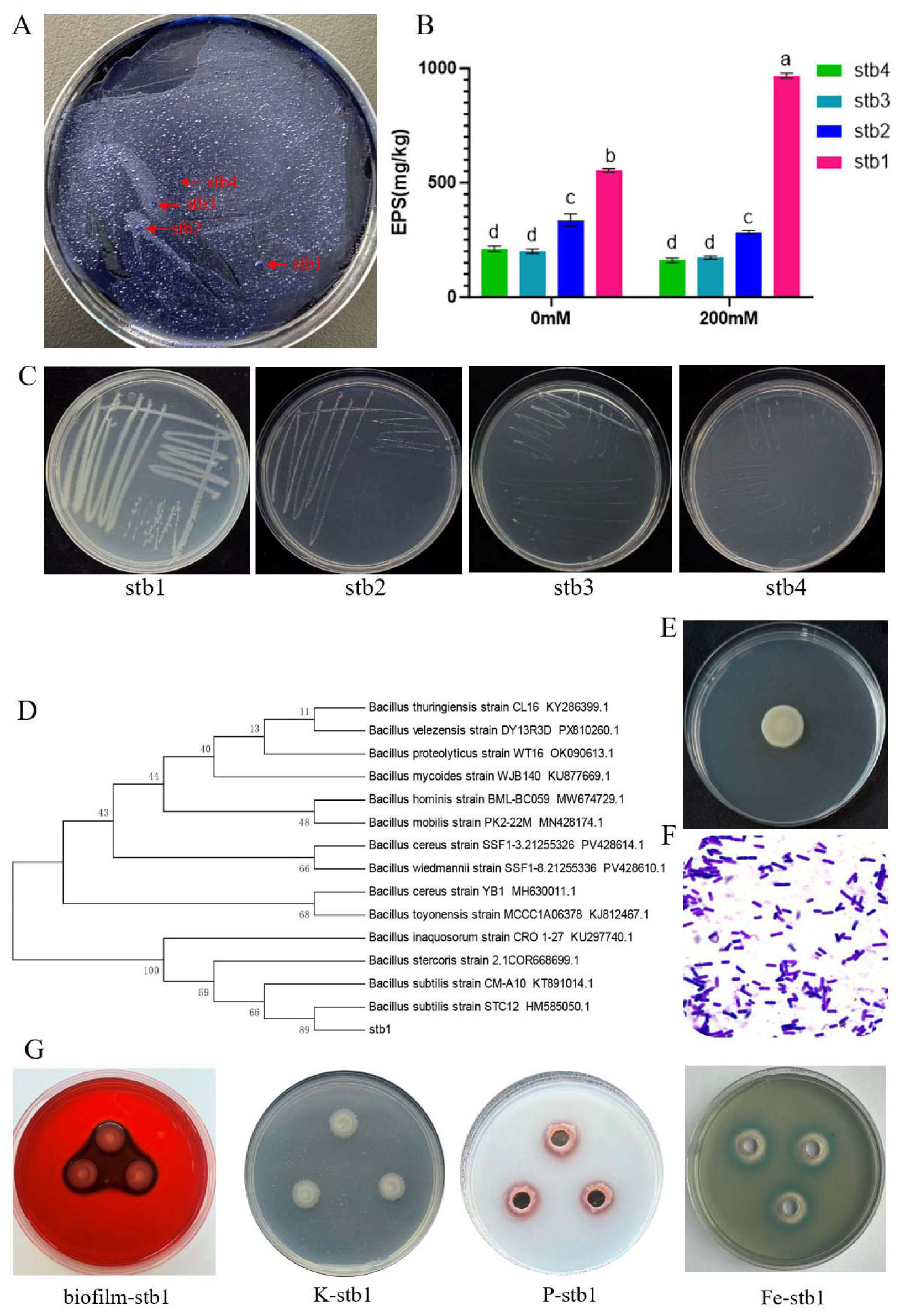
Isolation and identification of the salt-tolerant *Bacillus subtilis* stb1. (A) Four dominant strains were preliminarily screened on LB-aniline blue selective medium. Blue halos indicate EPS production. (B) EPS production by the four strains under 0 mM and 200 mM NaCl conditions. Different lowercase letters in the chart indicate significant differences (P < 0.05). (C) Growth of the four strains in LB medium containing 8% NaCl. (D) Phylogenetic tree analysis of stb1 and related *Bacillus subtilis* strains based on 16S rRNA gene sequences. (E) Colony morphology of stb1 on LB solid medium. (F) Gram staining results of stb1 (100× oil immersion lens). (G) Detection of growth-promoting characteristics of stb1 on different selective media, from left to right: biofilm formation (Congo red agar medium), potassium solubilization (potassium bacteria agar medium), phosphate solubilization (NBRIP medium), and siderophore production (CAS agar medium). The visible halos around colonies indicate positive results.

### The stb1 Promotes Grapevine Growth and Alleviates Salt Stress Damage

Potted grapevine plants with 4–5 leaves were pre-cultivated for 25 d. The pre-cultivated grapevine plants were subjected to 150 mM·L ¹ NaCl salt stress treatment, and grapevine plants irrigated with deionized water served as the control (CK). Compared with CK, after salt stress treatment, the plants were stunted, with yellowing leaves, poor root systems, and significantly weakened growth vigor. However, when *Bacillus subtilis* stb1 suspension was added simultaneously with the salt stress treatment, the growth conditions of both shoots and roots were partially restored compared with salt stress alone (Fig. 2A). Compared with the sole salt stress treatment, inoculation with stb1 increased the aboveground fresh weight and dry weight, belowground fresh weight and dry weight, and stem height of grapevine plants (Fig. 2B). Meanwhile, root morphological parameters including total root length (TRL), average root diameter (ARD), root surface area (RSA) and root volume (RV) were also markedly improved (Supplementary Fig 4). Salt stress reduced leaf chlorophyll content, chlorophyll fluorescence parameters and root activity, whereas these three indicators increased markedly following stb1 inoculation (Fig. 2C). The leaf gas exchange parameters, including intercellular CO concentration (Ci), net photosynthetic rate (Pn), stomatal conductance (Cond), and transpiration rate (Tr), exhibited a similar trend (Supplementary Fig 5). In addition, after salt stress treatment, proline content in leaves and roots increased substantially, while total amino acid content increased only slightly. After the addition of stb1, both proline and total amino acid contents in leaves and roots were significantly increased (Fig. 2D), suggesting that stb1 can induce amino acid accumulation. Further analysis of the degree of Na toxicity revealed that the addition of stb1 reduced Na content and the Na /K ratio in leaves and roots, effectively alleviating Na toxicity and maintaining ion homeostasis (Fig. 2E). Meanwhile, compared with salt stress alone, the addition of stb1 also reduced O, H O, and malondialdehyde contents in leaves and roots, and increased the GSH/GSSG ratio, improving the redox state and alleviating oxidative stress in plants (Fig. 2F). Collectively, these data indicate that *Bacillus subtilis* stb1 can enhance salt tolerance and promote growth in grapevine plants.

**Fig. 2.**
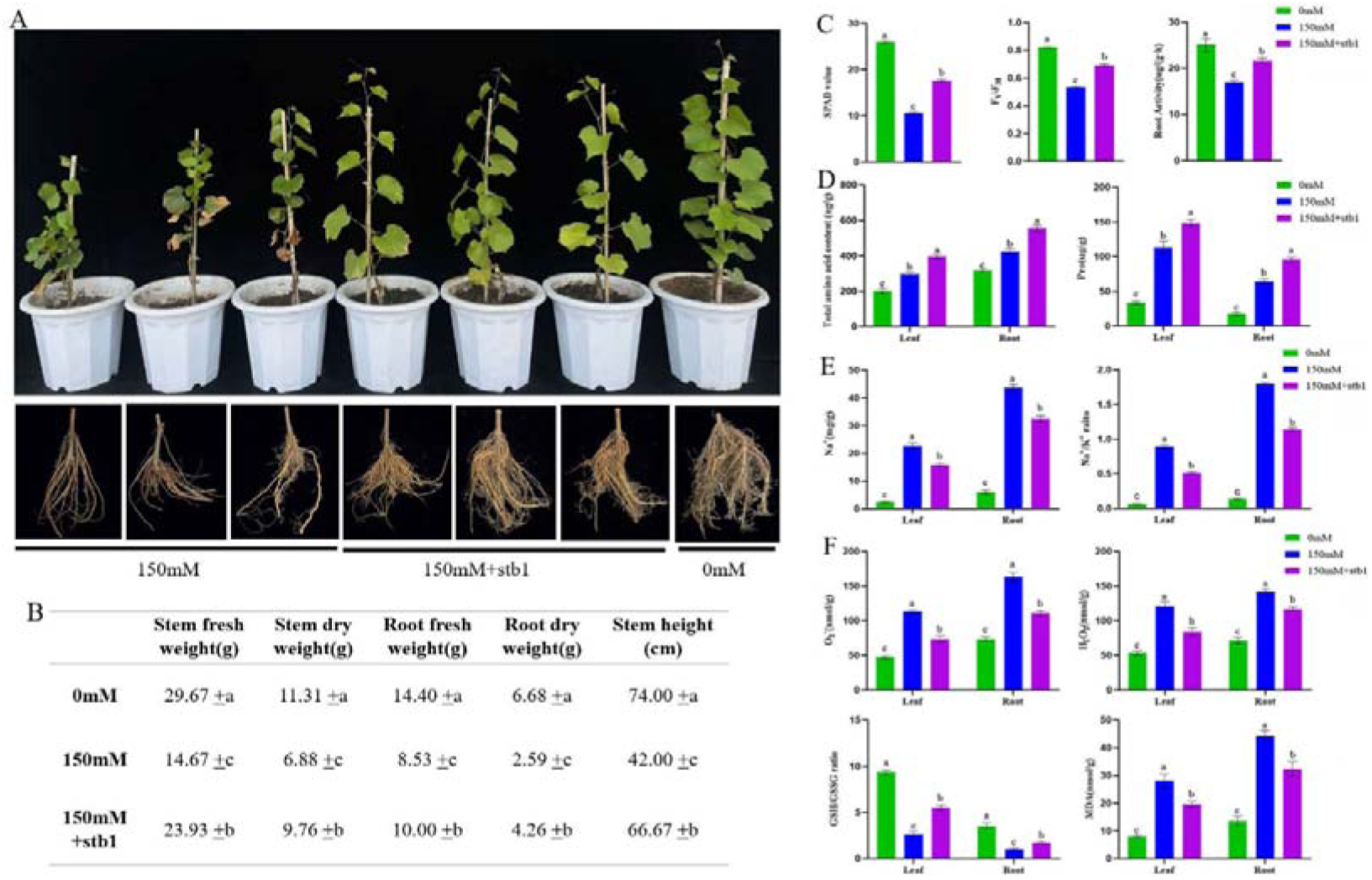
Effects of stb1 addition on growth and physiological characteristics of grapevine plants under salt stress. Different lowercase letters in the chart indicate significant differences (*P* < 0.05). (A) Phenotypes of potted grapevine plants with or without stb1 addition under normal conditions and salt stress. (B) Analysis of aboveground fresh weight, aboveground dry weight, root fresh weight, root dry weight, and stem height of grapevine plants under different treatments. Values are presented as mean±standard deviation (n= 6). (C) Analysis of SPAD values, maximum photochemical efficiency of PSII (Fv/Fm), and root activity in grapevine leaves under different treatments. (D) Analysis of total amino acid content and Pro content in leaves and roots of grapevine under different treatments (total amino acids measured and referred to in this study represent the total free amino acid content of plants). (E) Analysis of Na content and Na /K ratio in leaves and roots of grapevine under different treatments. (F) Analysis of O, H O, and MDA contents and GSH/GSSG ratio in leaves and roots of grapevine under different treatments.

### The stb1 reshapes Amino Acid Synthesis and Nitrogen Metabolism in Grapevine Under Salt Stress and Regulates the *GS* and *OS3* Expression

*Bacillus subtilis* stb1 can enhance salt tolerance in grapevine plants. To investigate the mechanism underlying its enhancement of plant salt tolerance, we performed metabolomic analysis on plants treated with or without stb1 under salt stress. The volcano plot of differential metabolites is shown in Supplementary Fig 6. Compound classification results showed that the differential metabolites were predominantly amino acids (Fig. 3A), and KEGG analysis also indicated that the differential metabolites were mainly enriched in amino acid metabolism (Fig. 3B), suggesting that stb1 primarily affects amino acid synthesis in grapevine plants. Transcriptomic analysis revealed that differentially expressed genes were significantly enriched in pathways such as nitrogen metabolism, carbon fixation in the Calvin cycle, and SNARE interactions in vesicular transport (with relatively high enrichment factors) (Fig. 3C), among which nitrogen metabolism is related to salt stress. As is well known, amino acid metabolism is a core component of nitrogen metabolism, and nitrogen metabolism provides the starting materials for the initiation of amino acid metabolism. Therefore, integrating metabolomic and transcriptomic analyses, stb1 may enhance salt tolerance in grapevine plants by inducing amino acid synthesis and nitrogen metabolism pathways. Further analysis of the significantly differentially expressed genes from the transcriptome (Fig. 3D) revealed that the addition of stb1 induced the expression of glucan endo-1,3-beta-glucosidase and beta-glucosidase 40 genes, which are associated with plant disease resistance and immunity. The differential expression of carly nodulin-75 and nodulin-related protein I genes may have functions in material transport, growth and development regulation, and disease defense in non-symbiotic plants. These differentially expressed genes are not directly associated with salt stress. However, the addition of stb1 also significantly induced the upregulation of the glutamine synthetase gene *GS*, which represents the initiation of nitrogen metabolism and amino acid synthesis. This result is consistent with the KEGG enrichment analysis of the metabolome and transcriptome. In addition, we identified an oxidative stress protein gene, *OS3*, that was downregulated. Oxidative stress represents an imbalance between cellular oxidation and antioxidation and plays a negative regulatory role under adverse stress. Therefore, *GS* and *OS3* were selected as candidate genes for functional verification in regulating salt stress in grapevine.

**Fig. 3.**
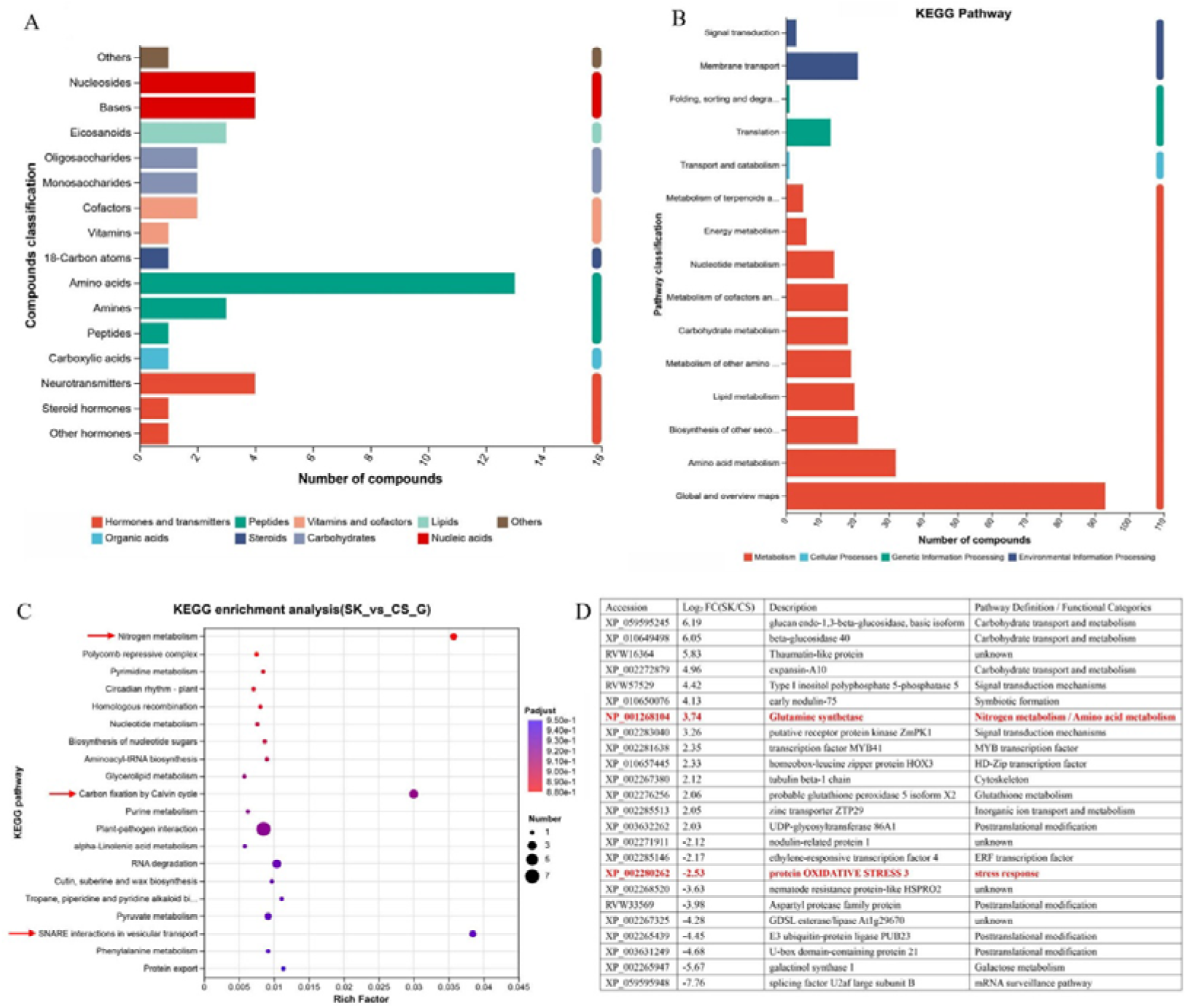
Metabolomic and transcriptomic analyses of grapevine plants with stb1 addition (SK) and without stb1 addition (CS) under salt stress. (A) Compound classification of differential metabolites in grapevine plants of the SKvsCS comparison group. (B) KEGG pathway enrichment analysis of differential metabolites in the SKvsCS comparison group. (C) KEGG pathway enrichment analysis of differentially expressed genes in the SKvsCS comparison group. The x-axis represents the enrichment factor, and the y-axis represents KEGG pathways. The dot size represents the number of genes annotated to the KEGG pathway, and the color from red to purple represents the level of enrichment significance. (D) Analysis of representative differentially expressed genes in the SKvsCS comparison group.

### Functional Analysis of Grapevine *GS* and *OS3* in Regulating Salt Stress in Arabidopsis thaliana, Grapevine Calli, and Grapevine Cuttings

The potential positive regulator GS (induced by stb1) and negative regulator OS3 (suppressed by stb1) identified above were heterologously transformed into Arabidopsis thaliana. Equal numbers of wild-type and transgenic Arabidopsis T2 seeds were cultured under normal and salt stress conditions for 10 d. The results showed that under salt stress conditions, seed germination rate and seedling growth of Arabidopsis were significantly reduced. Overexpression of *GS* enhanced seed germination rate and promoted seedling growth of Arabidopsis under salt stress, whereas overexpression of *OS3* reduced seed germination rate and inhibited seedling growth to a certain extent (Fig. 4A and B). Furthermore, *GS* and *OS3* were homologously transformed into grapevine calli, with calli overexpressing the empty vector as the control. All calli were subcultured under normal or salt stress conditions for 10 d with an initial weight of 0.2g. Under normal conditions, the weights of these transgenic calli were essentially the same. Under salt stress, the weight of calli overexpressing *GS* was significantly greater than that of the control, but the weight of calli overexpressing *OS3* showed almost no difference from the control (Fig. 4C and D). We then performed gene transformation in grapevine cuttings. Under normal conditions, plants and roots overexpressing *GS* and *OS3* showed no obvious changes (Fig. 4F). Under salt stress, the plants and roots of the control group grew poorly. Overexpression of *GS* significantly improved plant and root growth, with overall partial recovery. In contrast, the growth of plants and roots overexpressing *OS3* was slightly worse than that of the control. Through gene silencing experiments, we found that after silencing *GS*, grapevine plants and roots grew extremely poorly, and even after the addition of stb1, no improvement was observed. After silencing the negative regulator *OS3*, plant and root growth was improved (Fig. 4G). By analyzing relevant indicators in leaves and roots of *GS* and *OS3* transgenic cuttings, we found that under normal conditions, overexpression of *GS* increased total amino acid content in leaves and roots, with a greater increase in roots than in leaves. However, total amino acid content in leaves and roots overexpressing *OS3* showed no significant changes. Meanwhile, proline content in leaves and roots overexpressing *GS* and *OS3* also showed no significant changes. Under salt stress conditions, the addition of stb1 as well as overexpression of *GS* and *OS3* all increased total amino acid and proline contents in leaves and roots. However, after silencing *GS*, total amino acid and proline contents in leaves and roots decreased substantially, and no significant changes were observed even after the addition of stb1. This indicates that stb1 induces amino acid and proline accumulation through *GS*. After silencing *OS3*, total amino acid and proline contents in leaves and roots showed no significant changes. These results indicate that *GS* promotes amino acid synthesis, but under normal conditions, large amounts of osmotic substances are not required; therefore, total amino acid content increases while proline content shows no significant change. *OS3* is not associated with amino acid synthesis but can passively induce total amino acid and proline accumulation by aggravating oxidative stress under salt stress. Furthermore, by further analyzing the redox homeostasis of transgenic cuttings, we found that under normal conditions, overexpression of *GS* caused no significant changes in ROS levels (O and H O) in leaves and roots, with a slight increase in the GSH/GSSG ratio, whereas overexpression of *OS3* induced basal-level oxidative stress in leaves and roots, increasing ROS levels and decreasing GSH/GSSG. Under salt stress conditions, overexpression of *GS* reduced ROS levels and increased GSH/GSSG in leaves and roots, whereas overexpression of *OS3* substantially increased ROS levels and decreased GSH/GSSG in leaves and roots. Interestingly, silencing *GS* increased ROS levels and substantially decreased GSH/GSSG in leaves and roots. After the addition of stb1, ROS levels decreased to a certain extent, but the GSH/GSSG ratio showed no significant change, which is related to insufficient supply of amino acid precursors such as glutamate after *GS* silencing, limiting GSH synthesis. In summary, *Bacillus subtilis* stb1 enhances grapevine salt tolerance by regulating the expression of *GS* and *OS3*, inducing amino acid synthesis, and modulating ROS homeostasis.

**Fig. 4.**
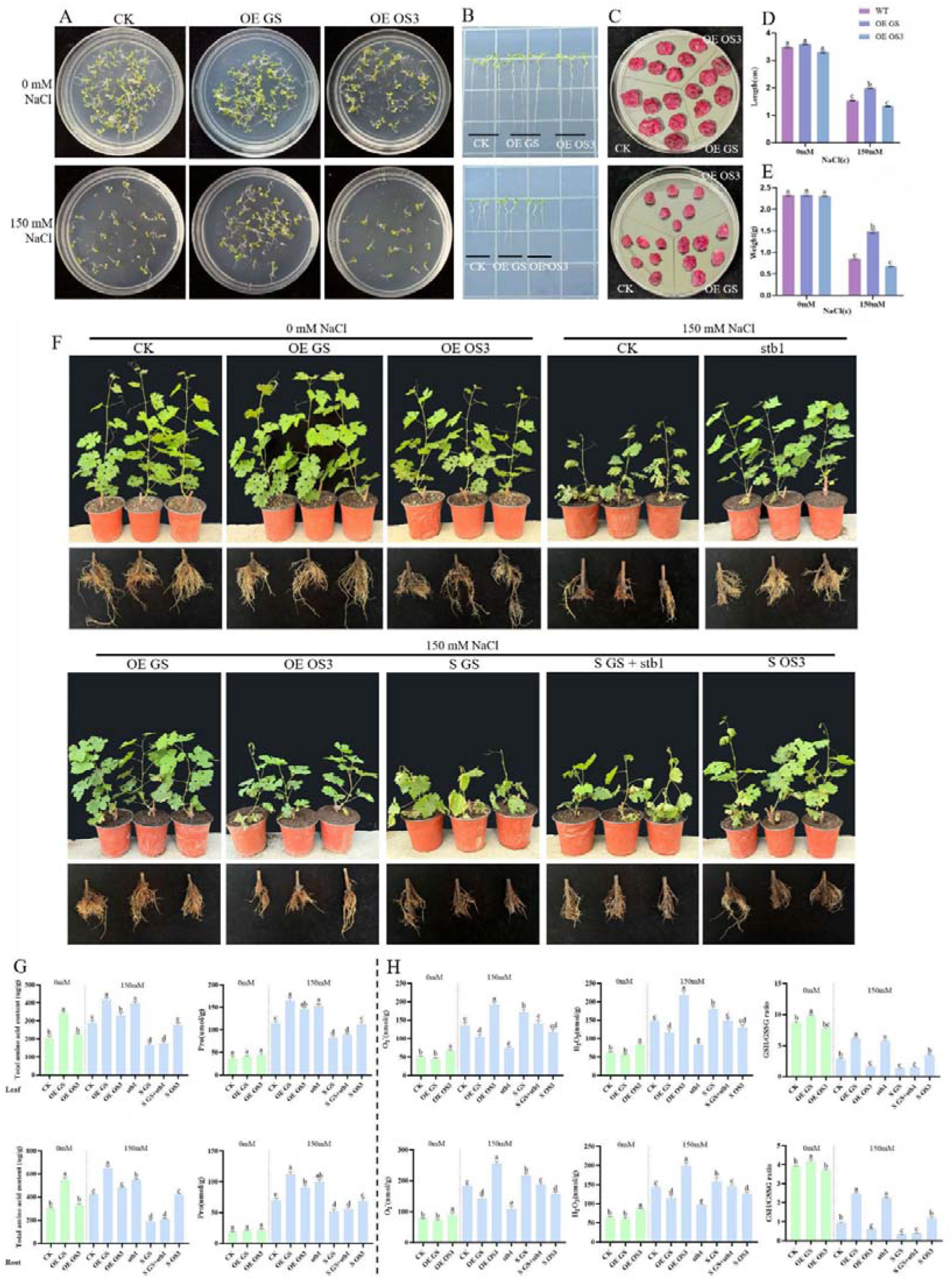
Functional analysis of grapevine *GS* and *OS3* in regulating salt stress in Arabidopsis thaliana, grapevine calli, and grapevine cuttings Different lowercase letters in the chart indicate significant differences (P < 0.05). (A–B, D) Seed germination rate analysis (A), seedling growth phenotype (B), and seedling length (D) of Arabidopsis overexpressing *GS* and *OS3* under 0 and 150 mM NaCl treatments. CK: Arabidopsis overexpressing the empty vector. OE GS: Arabidopsis overexpressing grapevine *GS*. OE OS3: Arabidopsis overexpressing grapevine *OS3*. (C, E) Phenotype (C) and weight (E) of grapevine calli overexpressing *GS* and *OS3* after 10 d of growth under 0 and 150 mM NaCl treatments. CK: grapevine calli overexpressing the empty vector. OE GS: grapevine calli overexpressing *GS*. OE OS3: grapevine calli overexpressing *OS3*. (F–H) Plant phenotype analysis (F), total amino acid and proline contents in leaves and roots (G), and O and H O contents and GSH/GSSG ratio in leaves and roots (H) of grapevine cuttings with overexpression and silencing of *GS* and *OS3*, as well as stb1 addition, under salt stress. CK: grapevine cuttings overexpressing the empty vector. OE GS: grapevine cuttings overexpressing *GS*. OE OS3: grapevine cuttings overexpressing *OS3*. stb1: addition of *Bacillus subtilis* stb1 to CK. S GS: grapevine cuttings with silenced *GS*. S OS3: grapevine cuttings with silenced *OS3*. S GS + stb1: addition of *Bacillus subtilis* stb1 to grapevine cuttings with silenced *GS*.

### Screening of Grapevine Root Exudates Under Salt Stress

The above results identified the function of *Bacillus subtilis* stb1 in regulating grapevine *GS* and *OS3* to enhance plant salt tolerance. How, then, does stb1 colonize grapevine roots to exert its effects, or how do grapevine plants influence or recruit stb1? The “cry for help” response is a phenomenon in which plants “actively recruit” beneficial bacteria through root exudates to cope with stress ^[17]^. Therefore, we hypothesized that grapevine root exudates under salt stress might have a recruiting effect on stb1. We selected two representative grapevine cultivars previously screened in our laboratory, ‘1103P’ and ‘Beta’, and subjected their roots to salt stress treatment via hydroponic culture (Fig. 5A). Root exudates were collected from ‘1103P’ (PC) and ‘Beta’ (BC) without salt stress treatment, as well as from salt-stressed ‘1103P’ (PS) and ‘Beta’ (BS), for metabolomic analysis. PCA analysis indicated good reproducibility within replicates of different comparison groups and good consistency before and after salt stress treatment (Fig. 5B). Compound clustering and KEGG analysis of differential metabolites between the two comparison groups, BSvsBC and PSvsPC, revealed that root exudates after salt stress were mainly secondary metabolites such as lipids and lipid-like molecules, phenylpropanoids and polyketides, and organic acids and derivatives, and were mainly enriched in salt stress-related metabolic pathways such as phenolics, terpenoids, and flavonoids (Fig. 5C, D). Further analysis of the specific differential metabolites between the BSvsBC and PSvsPC comparison groups, as shown in Fig. 5E, revealed that only nine metabolites were upregulated by salt stress and shared between the two comparison groups, namely benzoic acid, terephthalic acid, 2,6-dihydroxybenzoic acid, nicotinic acid, cinnamyl acetate, epicatechin, cinnamic acid, 2-hydroxycinnamic acid, and naringenin. These were regarded as potential root exudates capable of recruiting *Bacillus subtilis* stb1 for subsequent analysis.

**Fig. 5.**
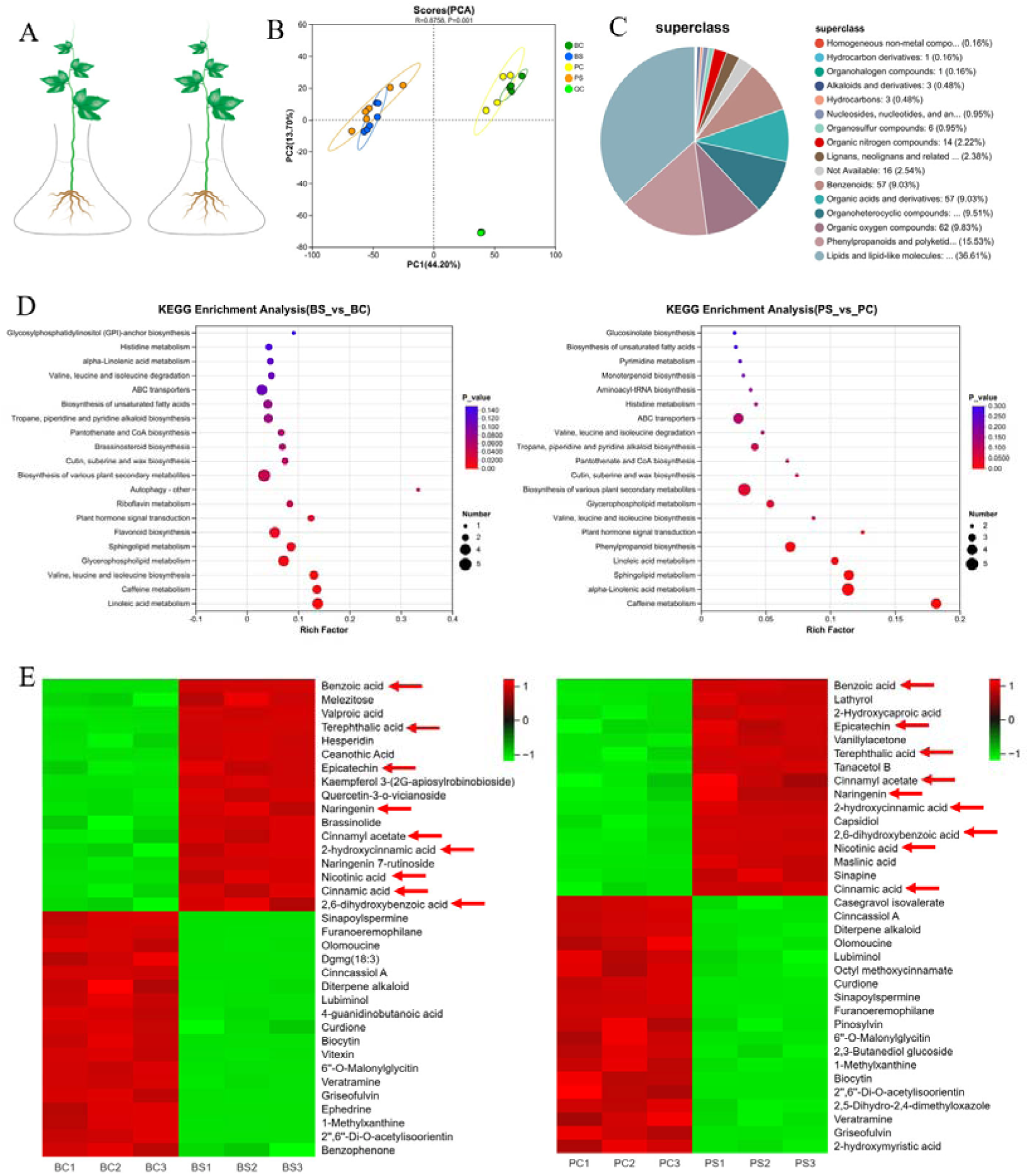
Metabolomic analysis and screening of grapevine root exudates under salt stress ‘1103P’ (PC) and ‘Beta’ (BC): grapevine plants without salt stress treatment. ‘1103P’ (PS) and ‘Beta’ (BS): grapevine plants under salt stress treatment. (A) Schematic diagram of the experimental setup for collecting grapevine root exudates under 0 and 150 mM NaCl treatments via hydroponic culture. (B) Principal component analysis (PCA) of the metabolome of root exudates from different treatment groups, showing within-group reproducibility and between-group separation. (C) Compound clustering analysis of differential metabolites between the two comparison groups BSvsBC and PSvsPC. (D) KEGG pathway enrichment analysis of differential metabolites between the two comparison groups BSvsBC and PSvsPC. (E) Analysis of specific differential metabolites between the two comparison groups BSvsBC and PSvsPC. Red represents upregulation, and green represents downregulation.

### Effects of Key Root Exudates on *Bacillus subtilis* stb1

To screen root exudates with effects on *Bacillus subtilis* stb1, we examined the swarming motility of stb1. The nine root exudates screened above were individually added to LB medium, with medium without root exudates as the control. stb1 (OD = 0.6) was inoculated at the center of the medium, and the swarming behavior of stb1 was observed. As shown in Fig. 6A, compared with the control, the addition of benzoic acid, 2-hydroxycinnamic acid, nicotinic acid, and terephthalic acid resulted in obvious swarming motility of stb1. The addition of epicatechin, naringenin, and 2,6-dihydroxybenzoic acid resulted in certain swarming motility of stb1, but with relatively poor effects. In contrast, the addition of cinnamic acid and cinnamyl acetate had almost no effect on the swarming motility of stb1. This indicates that the root exudates benzoic acid, 2-hydroxycinnamic acid, nicotinic acid, and terephthalic acid may have pronounced effects on stb1. Meanwhile, we also measured the effect of root exudates on the growth of stb1. Two hundred microliters of stb1 suspension (OD = 0.6) were added to LB liquid medium supplemented with root exudates. The strain growth is shown in Fig. 6B. The rapid growth phase of stb1 began at 12 h, and there were no significant differences in stb1 growth among different treatments. From 36 h onward, stb1 growth entered the stationary phase, and the growth of stb1 supplemented with 2,6-dihydroxybenzoic acid, terephthalic acid, and benzoic acid was significantly higher than that of the control (without root exudates), indicating that 2,6-dihydroxybenzoic acid, terephthalic acid, and benzoic acid can increase the growth of stb1. In addition, we analyzed the effect of root exudates on biofilm formation by stb1, and the results are shown in Fig. 6C. Except for cinnamyl acetate, the addition of the other eight root exudates promoted biofilm formation by *Bacillus subtilis* stb1, among which benzoic acid and terephthalic acid resulted in significantly greater biofilm formation by stb1 than the control (without root exudates). To further verify the effects of root exudates on stb1, we conducted chemotaxis assays of stb1. The control was chemotaxis buffer without root exudates. As shown in Fig. 6D, only the chemotaxis buffer supplemented with benzoic acid and terephthalic acid could substantially recruit *Bacillus subtilis* stb1, with significantly more colonies on the plates than the control, and stb1 still grew after further dilution by 10-fold and 50-fold. In summary, only benzoic acid and terephthalic acid exhibited pronounced effects on the swarming motility, growth, biofilm formation, and chemotactic recruitment of stb1. Therefore, they were regarded as the key root exudates for recruiting stb1.

**Fig. 6.**
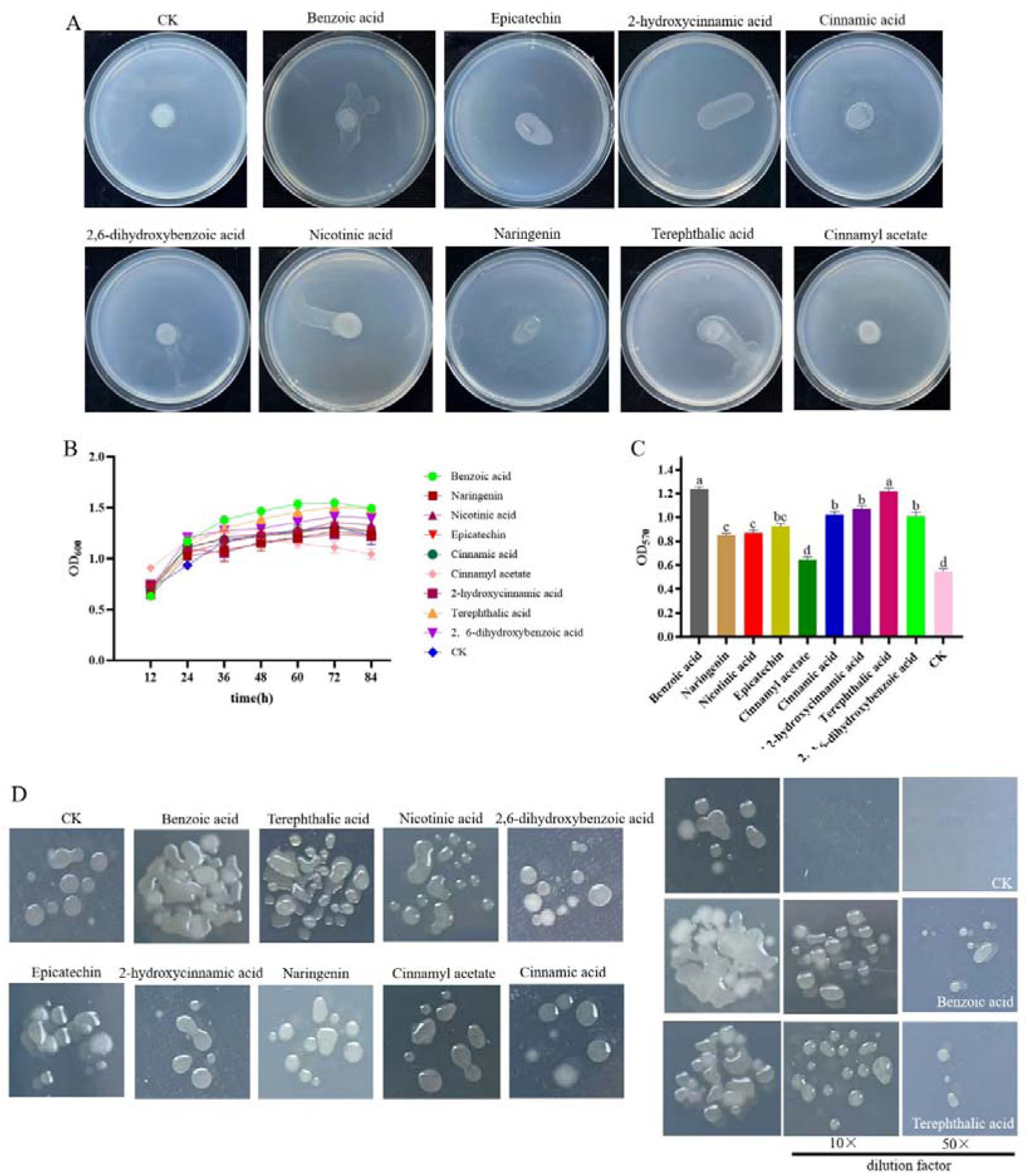
Swarming motility, growth, biofilm formation, and chemotaxis assays of *Bacillus subtilis* stb1 demonstrating the pronounced effects of benzoic acid and terephthalic acid on stb1. (A) Effects of the nine screened root exudates on the swarming motility of stb1. (B) Growth curves (OD) of stb1 in LB liquid medium under different root exudate treatments. (C) Effects of different root exudates on biofilm formation capacity of stb1 (crystal violet staining, OD). Different lowercase letters in the figure indicate significant differences (P < 0.05). (D) Capillary chemotaxis assay evaluating the chemotactic recruitment effects of different root exudates on stb1. CK is the control group without root exudates.

### Benzoic Acid and Terephthalic Acid Recruit stb1 for Colonization and Enhance Salt Tolerance in Grapevine Plants

The GFP protein was introduced into *Bacillus subtilis* stb1 to confer green fluorescence for convenient observation. Potted grapevine plants were subjected to the following treatments: salt stress (CK+S), salt stress + stb1 (CK+S+stb1), salt stress + stb1 + exogenous benzoic acid (CK+S+stb1+B), and salt stress + stb1 + exogenous terephthalic acid (CK+S+stb1+T), with no salt stress (CK) as the control. The results showed that under salt stress treatment, the addition of stb1 partially restored grapevine plant growth, with increases in stem height, dry weight, and fresh weight. When benzoic acid or terephthalic acid was additionally applied, plant growth vigor, stem height, dry weight, and fresh weight showed no significant differences from CK (Fig. 7A, D). Fluorescence observation revealed that under salt stress, roots exhibited some autofluorescence. After the addition of stb1, benzoic acid and terephthalic acid secreted by the roots could recruit stb1 for colonization, with fluorescence greatly enhanced. When exogenous benzoic acid or terephthalic acid was further added, more stb1 was recruited to colonize the roots, with fluorescence further enhanced (Fig. 7B). By analyzing the expression levels of the two key genes, *GS* and *OS3*, we found that under salt stress, *GS* expression showed no significant change, whereas *OS3* was substantially increased. After the addition of stb1, *GS* expression was significantly increased and *OS3* was markedly reduced. When exogenous benzoic acid or terephthalic acid was further added, *GS* and *OS3* expression levels were slightly increased and decreased, respectively (Fig. 7C). Combined with the above findings, these results indicate that benzoic acid and terephthalic acid can recruit stb1 for colonization, and further verify that stb1 colonization regulates *GS* and *OS3* expression in grapevine plants.

**Fig. 7.**
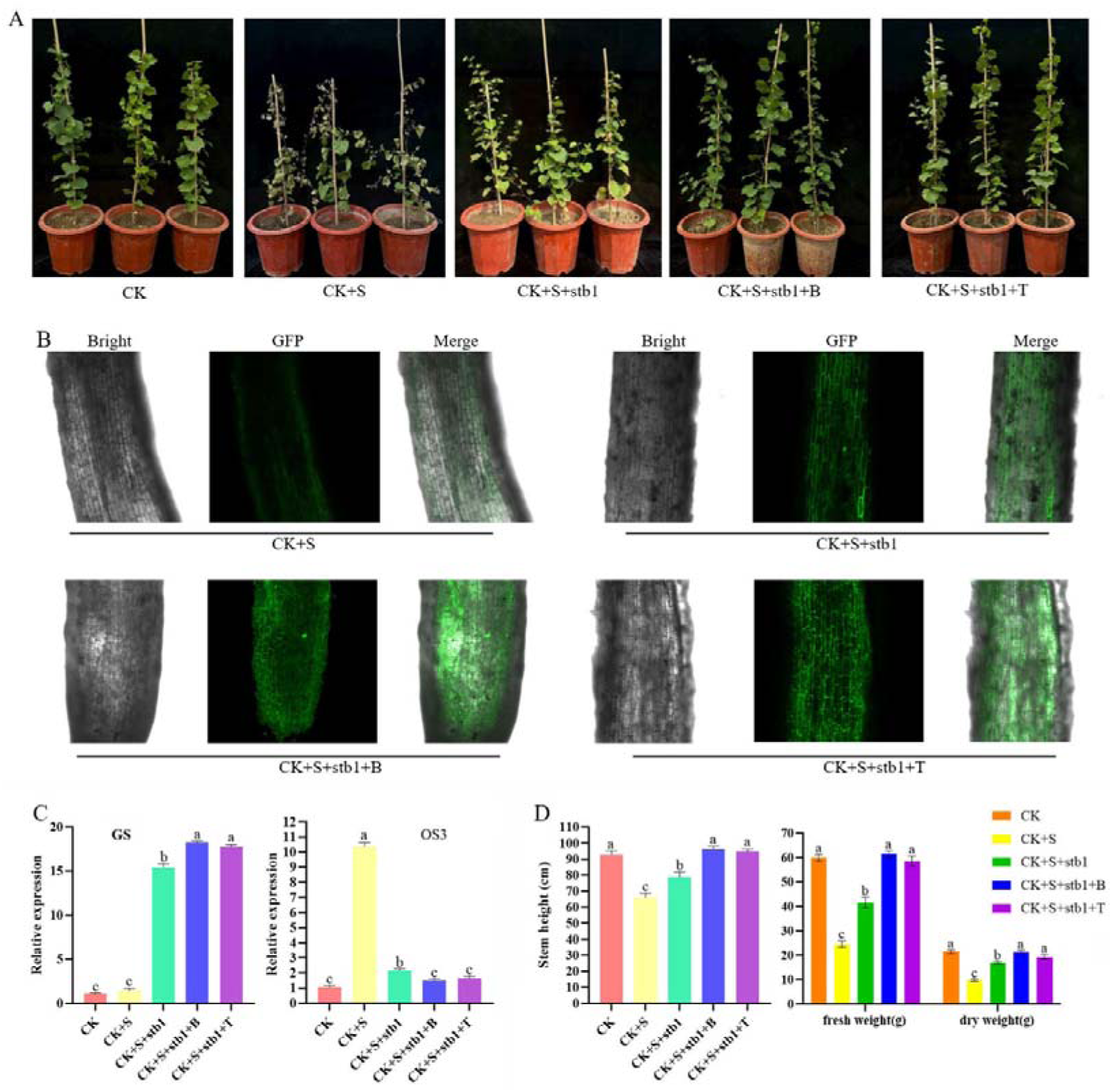
Exogenous benzoic acid and terephthalic acid recruit *Bacillus subtilis* stb1 to colonize grapevine roots and enhance salt tolerance. (A) Phenotypes of grapevine plants under different treatments. CK: control group without salt stress treatment. CK+S: 150 mM salt stress treatment. CK+S+stb1: 150 mM salt stress treatment with stb1 addition. CK+S+stb1+B: 150 mM salt stress treatment with stb1 and exogenous benzoic acid addition. CK+S+stb1+T: 150 mM salt stress treatment with stb1 and exogenous terephthalic acid addition. (B) Fluorescence observation of GFP-labeled stb1 colonization on grapevine roots. (C) Expression levels of GS and OS3 in grapevine plants under different treatments. (D) Stem height, fresh weight, and dry weight of grapevine plants under different treatments. Different lowercase letters in the figure indicate significant differences (P < 0.05).

## Discussion

Plant growth-promoting bacteria have been widely demonstrated to enhance plant tolerance to abiotic stress through multiple mechanisms, including regulation of plant hormones and signaling pathways, remodeling of internal plant metabolic processes, and improvement of the rhizosphere microecological environment [36]. In this study, we isolated and identified the salt-tolerant growth-promoting bacterium *Bacillus subtilis* stb1 from a grapevine saline-alkali soil environment and found that stb1 enhances grapevine salt tolerance by regulating the expression of the glutamine synthetase gene *GS* and the oxidative stress protein gene *OS3* in grapevine plants, synergistically modulating amino acid synthesis and redox homeostasis. Meanwhile, we found that benzoic acid and terephthalic acid in grapevine root exudates under salt stress recruit stb1 to colonize the roots, forming a positive feedback regulatory network of “plant-microbe” interactions.

The stb1 strain screened in this study was identified as *Bacillus subtilis* and possesses functions such as biofilm formation, phosphate solubilization, potassium solubilization, and siderophore production, which are consistent with the previously reported growth-promoting characteristics of *Bacillus subtilis* [37,38]. As a typical plant growth-promoting bacterium, *Bacillus subtilis* enhances plant salt tolerance through multiple physiological and molecular pathways. This strain can achieve effective colonization and form biofilms on plant roots, constructing a rhizosphere microecological barrier, regulating the plant SOS signaling pathway and ion transport-related genes, promoting osmotic substance accumulation, and inducing the antioxidant defense system [39–41]. In cucumber, *Bacillus subtilis* B21 isolated from saline-alkali soil synthesizes IAA via the tryptamine pathway; bacterial-derived IAA is perceived by the host plant, which then upregulates key genes in the auxin signaling pathway, induces ROS scavenging, and ultimately improves salt tolerance [42]. In barley, *Bacillus subtilis* IB22 promotes root ABA accumulation by upregulating the root ABA synthesis gene HvNCED2 and downregulating the catabolic gene HvCYP707A1, while inhibiting ABA transport from roots to shoots, improving leaf water status and alleviating the inhibition of plant growth under salt stress [43]. In this study, stb1 was found to significantly alleviate salt damage phenotypes in grapevine, increase plant biomass, chlorophyll content, and root activity, reduce ROS accumulation, alleviate Na toxicity, and promote the synthesis of proline and total amino acids. However, the physiological effects induced by stb1 alone are insufficient to reveal the essence of the interaction. The transcriptional and metabolic reprogramming that occurs in the host grapevine after receiving microbial signals represents the intrinsic core of the salt tolerance mechanism.

Integrated transcriptomic-metabolomic analysis revealed that after the addition of stb1 to potted grapevines, the differential metabolites were predominantly amino acids and were significantly enriched in amino acid metabolism pathways, while differentially expressed genes were significantly enriched in nitrogen metabolism pathways. This indicates that stb1 primarily mediates the salt tolerance response by remodeling the nitrogen metabolism and amino acid synthesis networks in grapevine. Glutamine synthetase (GS) is the rate-limiting enzyme of the GS-GOGAT cycle, responsible for inorganic nitrogen assimilation and serving as a key hub linking nitrogen uptake and amino acid synthesis. It plays a positive regulatory role in salt stress responses in crops such as rice and wheat [44–45]. In this study, stb1 treatment significantly upregulated *GS* expression while suppressing the expression of the oxidative stress protein gene *OS3*. *OS3* belongs to the oxidative stress protein family, and some members of this family can act as negative regulators to aggravate salt stress-induced oxidative damage and induce ROS accumulation [46–47].

Through heterologous transformation in Arabidopsis thaliana and homologous overexpression and silencing experiments in grapevine calli and cuttings, *GS* was demonstrated to be the core positive regulatory gene mediating stb1-induced salt tolerance in grapevine. Overexpression of *GS* increased total amino acid and proline contents and reduced ROS levels, while increasing the GSH/GSSG ratio under salt stress. Silencing *GS* under salt stress led to severely impaired plant growth that could not be rescued by the addition of stb1, further demonstrating that the salt tolerance effect induced by stb1 is highly dependent on *GS* expression, and that *GS* is an essential downstream target for stb1 to exert its salt-tolerant growth-promoting function. This finding is consistent with the dual functions of *GS* in nitrogen metabolism and antioxidant defense [48–49]. *GS* catalyzes the assimilation of ammonium ions into glutamine, providing precursors for amino acid synthesis, while the Glu-Gln cycle plays a key role in maintaining cellular nitrogen homeostasis. *OS3*, in contrast, exhibits a negative regulatory role under salt stress. Overexpression of *OS3* aggravated reactive oxygen species accumulation, and silencing *OS3* partially improved the salt-tolerant phenotype of grapevine. However, *OS3* does not directly participate in amino acid synthesis but passively induces amino acid accumulation mainly by aggravating oxidative stress. In summary, stb1 simultaneously regulates two pathways, *GS* and *OS3*: by upregulating *GS*, it activates nitrogen assimilation and amino acid synthesis, providing metabolic precursors for osmoprotectants and glutathione synthesis, while downregulating *OS3* attenuates oxidative stress damage. Together, they synergistically maintain amino acid synthesis and redox homeostasis in grapevine under salt stress.

Notably, this study systematically identified, for the first time, the key chemical signals in grapevine root exudates under salt stress that are capable of recruiting stb1. Root exudates serve as important mediators of the “dialogue” between plants and soil microorganisms [50–51]. Ren et al. [52] pointed out that root exudation patterns change under salt stress, which can enrich beneficial microbial taxa such as Sphingomonas and Streptomyces. We screened benzoic acid and terephthalic acid from grapevine root exudates under salt stress, which exhibited significant effects on the swarming motility, growth, biofilm formation, and chemotactic recruitment of stb1, providing specific chemical signal evidence at the metabolite level. Previous studies have mostly focused on organic acids such as malic acid and citric acid in recruiting beneficial microorganisms [53–54], whereas this study reports for the first time the function of the phenolic acids benzoic acid and terephthalic acid in grapevine–*Bacillus subtilis* interactions, enriching the chemical signal library of plant–microbe interactions. Further pot validation experiments showed that exogenous application of benzoic acid or terephthalic acid significantly enhanced the colonization density of stb1 on grapevine roots and synergistically improved plant salt tolerance. This is consistent with studies on root exudate-mediated selective enrichment of microorganisms [55–56]. This study links root exudate signals, microbial colonization, host gene regulation, and physiological responses into a complete regulatory network, providing direct evidence for “plants actively recruiting beneficial bacteria to cope with stress.”

## Conclusion

This study links “root exudates–bacterial colonization–host molecular regulation”, incorporating the plant “cry for help” strategy into the salt tolerance regulatory network of grapevine, with the integrated model shown in Fig. 8. Under salt stress, grapevine roots secrete benzoic acid and terephthalic acid to recruit *Bacillus subtilis* stb1 to colonize the roots. stb1 promotes amino acid synthesis and nitrogen metabolism by upregulating *GS* expression, while simultaneously attenuating oxidative stress by downregulating *OS3* expression, thereby synergistically enhancing salt tolerance in grapevine. This finding not only deepens the understanding of grapevine–rhizosphere microbe interaction mechanisms but also provides a theoretical basis and candidate strain resources for the development of microbial fertilizers in grapevine cultivation in saline-alkali soils.

**Fig. 8.**
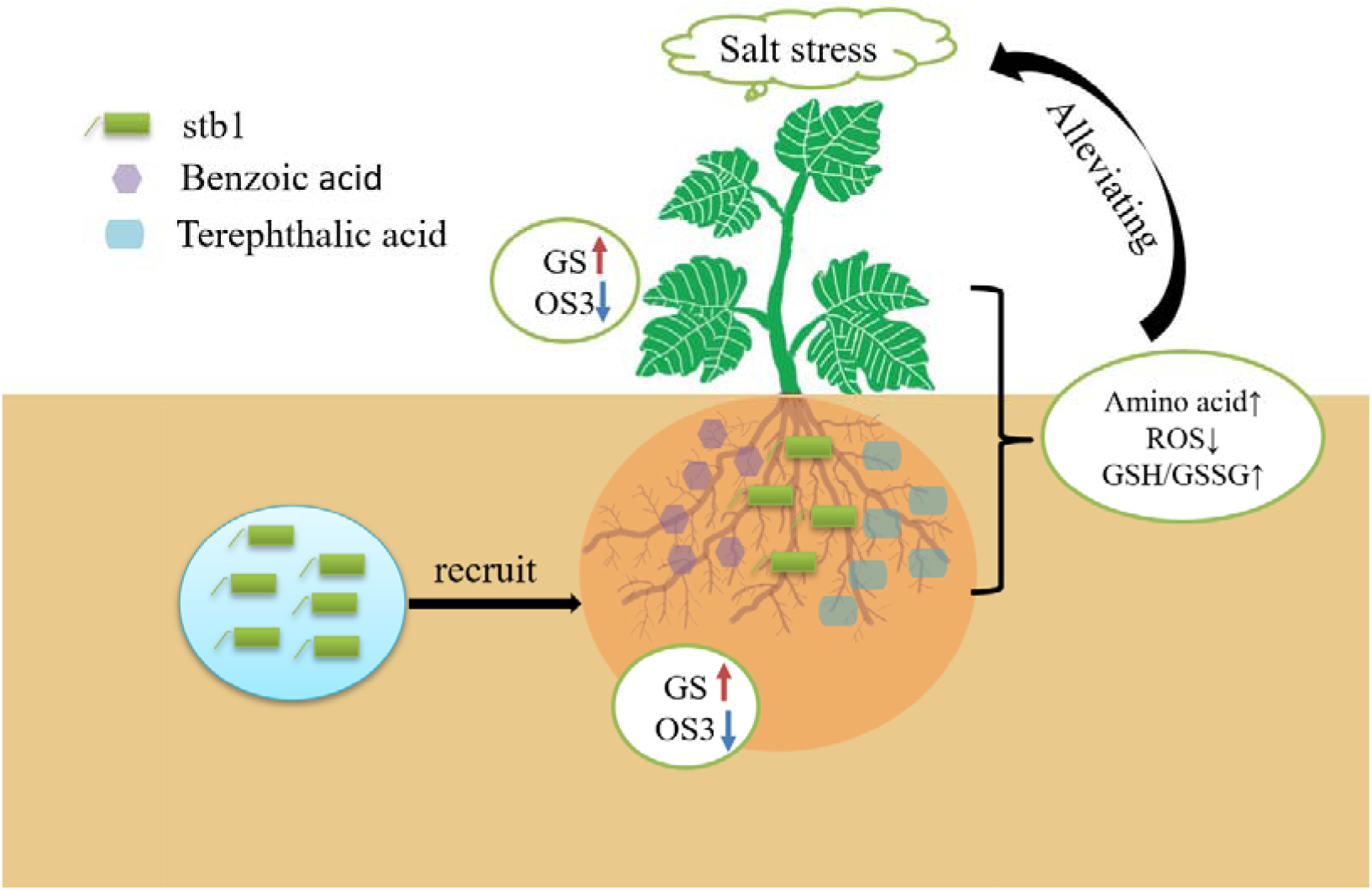
Schematic model of grapevine enhancing salt tolerance by recruiting *Bacillus subtilis* stb1 for colonization via the root exudates benzoic acid and terephthalic acid under salt stress. The ↑ and ↓ indicate upregulation and downregulation of gene expression or metabolite levels, respectively.

## Acknowledgements

We thank Professor Du Yuanpeng and Associate Professor Gao Zhen for their careful guidance and constructive comments on this study.

## Author contributions

P.X. designed the experiments. X.X., X.W., W.Y., X.L., and J.L. collected and analyzed the data. P.X., X.X., W.Y., and J.L. performed the experiments. P.X. wrote the manuscript. Q.S., Z.G., and Y.D. revised the manuscript. All authors read and approved the manuscript.

## Funding

This work was supported by the China Agriculture Research System for the Grape Industry and the National Natural Science Foundation of China (32572960).

## Competing interests

The authors declare no competing interests.

## Additional information

The supplementary information has been uploaded.

## Data availability

All original omics datasets and supporting materials can be provided upon request.

## Notes

### Competing Interest Statement

The authors have declared no competing interest.

