## supplementary for "Benzoic and terephthalic acids recruit Bacillus subtilis to colonize roots and enhance grapevine salt tolerance"

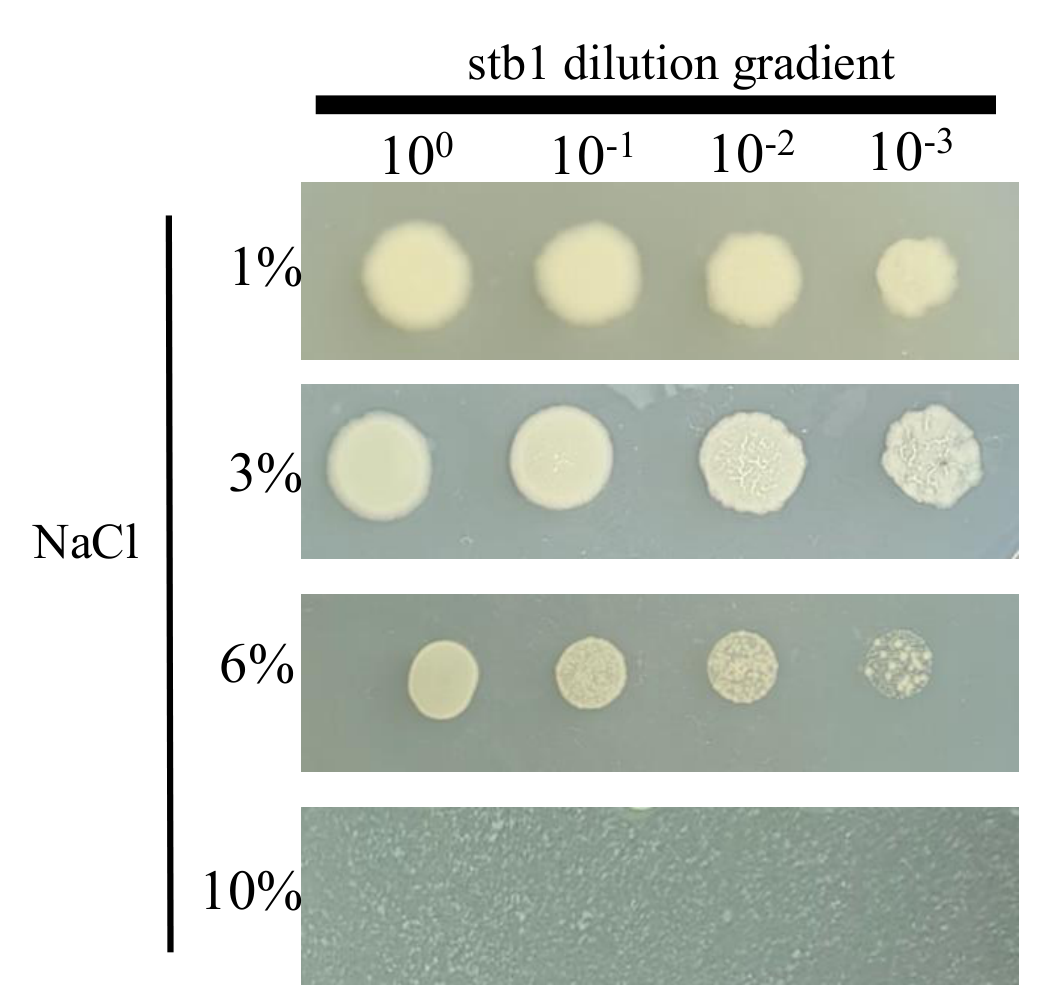

**Supplementary Fig 1.** Salt tolerance verification of stb1 by serial dilution spot inoculation.

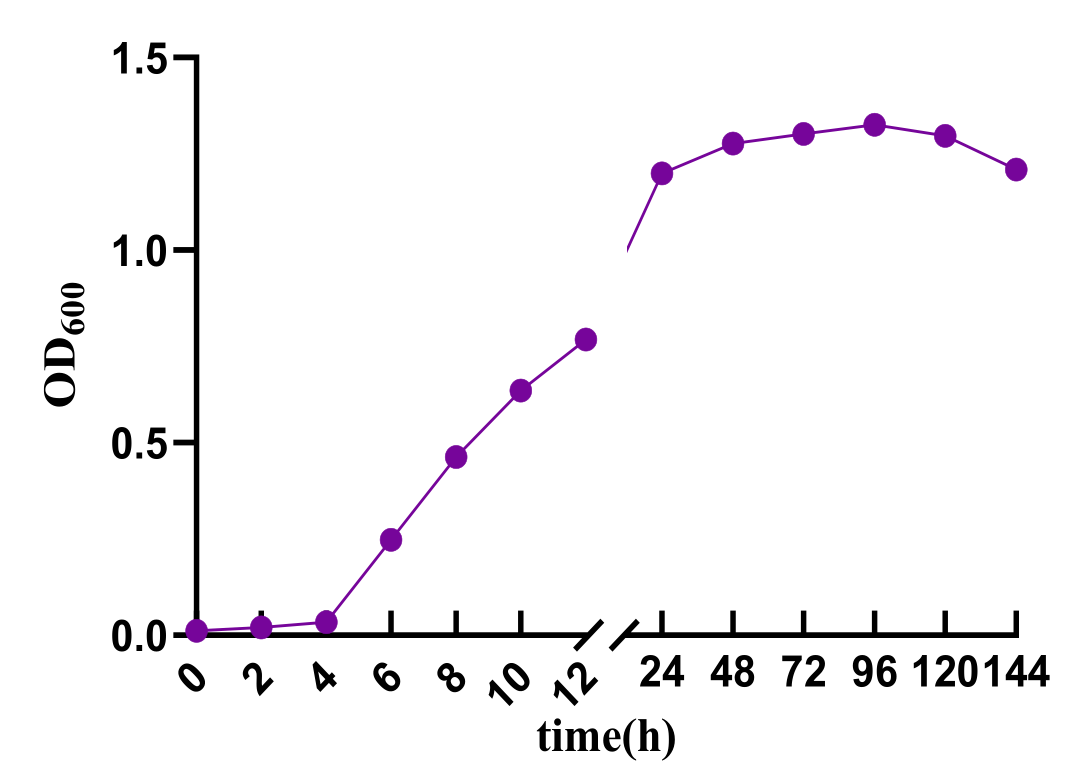

**Supplementary Fig 2.** Growth curve of stb1 determined by OD₆₀₀.

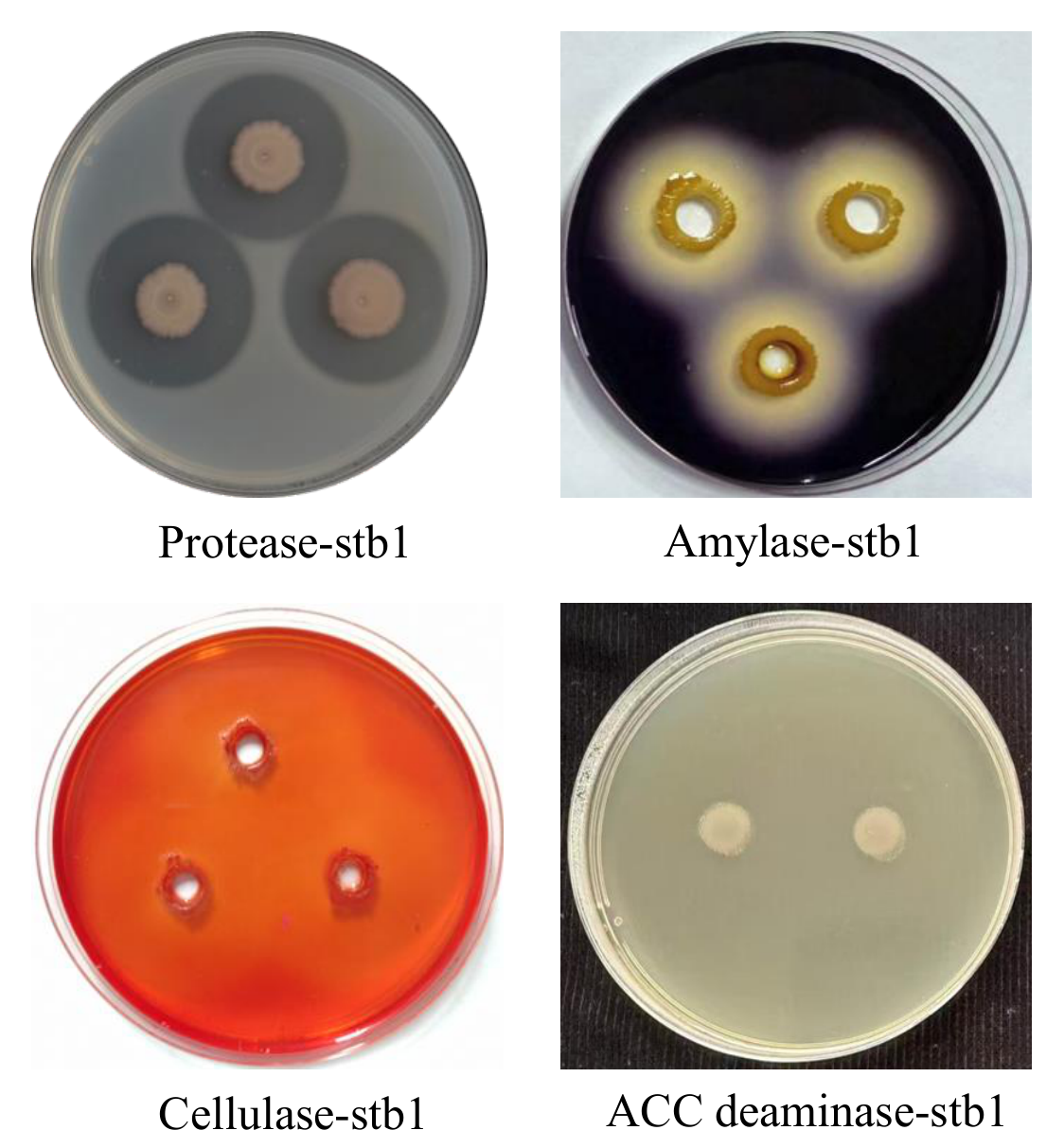

**Supplementary Fig 3.** Plant-growth-promoting functional assays of stb1, including protease, amylase, cellulase and ACC deaminase activities. The transparent or colored halo zones around colonies indicate positive enzyme-producing activity.

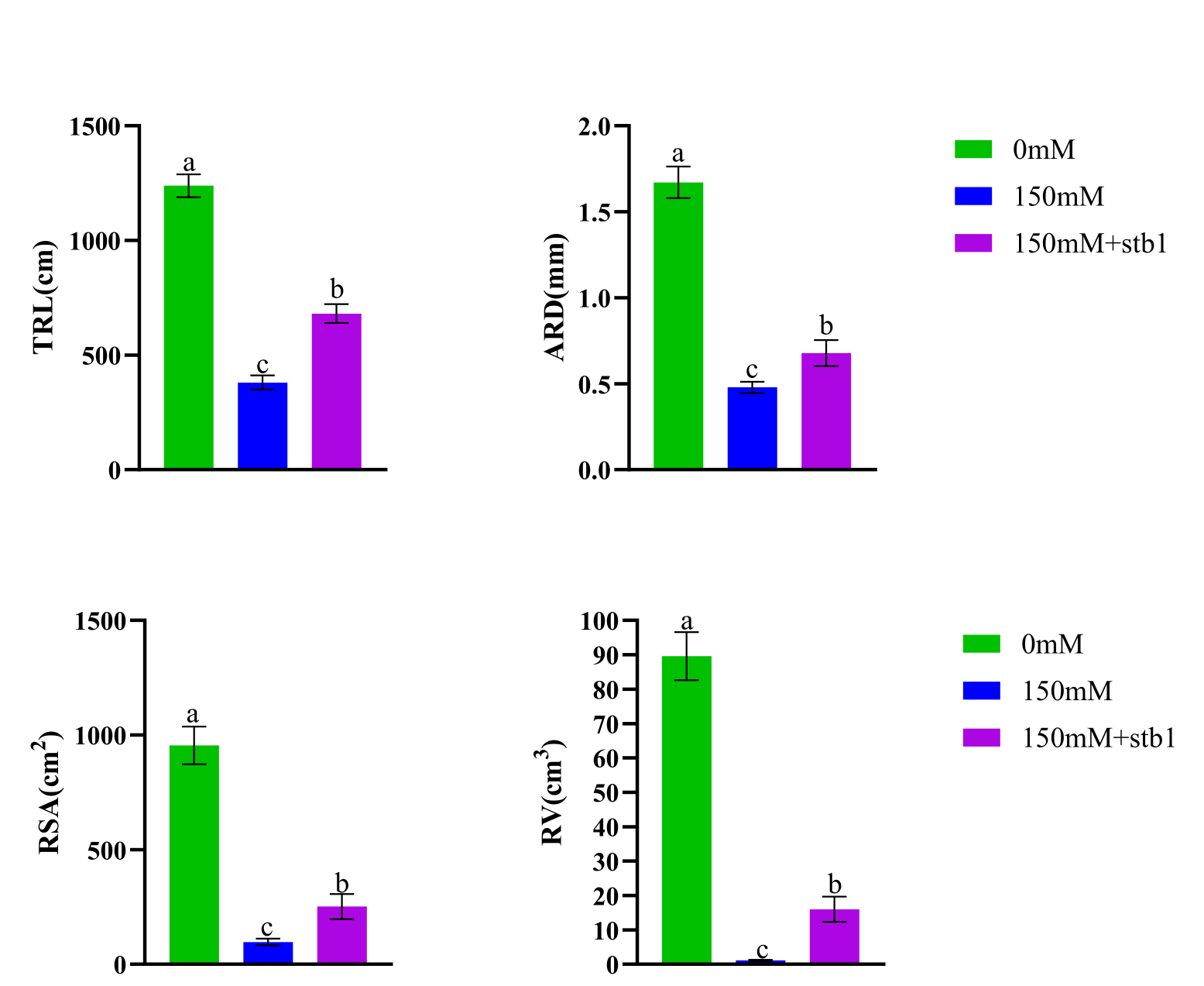

**Supplementary Fig 4.** Effects of stb1 on root morphological traits of grape seedlings under 150 mM NaCl stress. TRL, total root length. ARD, average root diameter. RSA, root surface area. RV, root volume. Different lowercase letters indicate significant differences (P < 0.05).

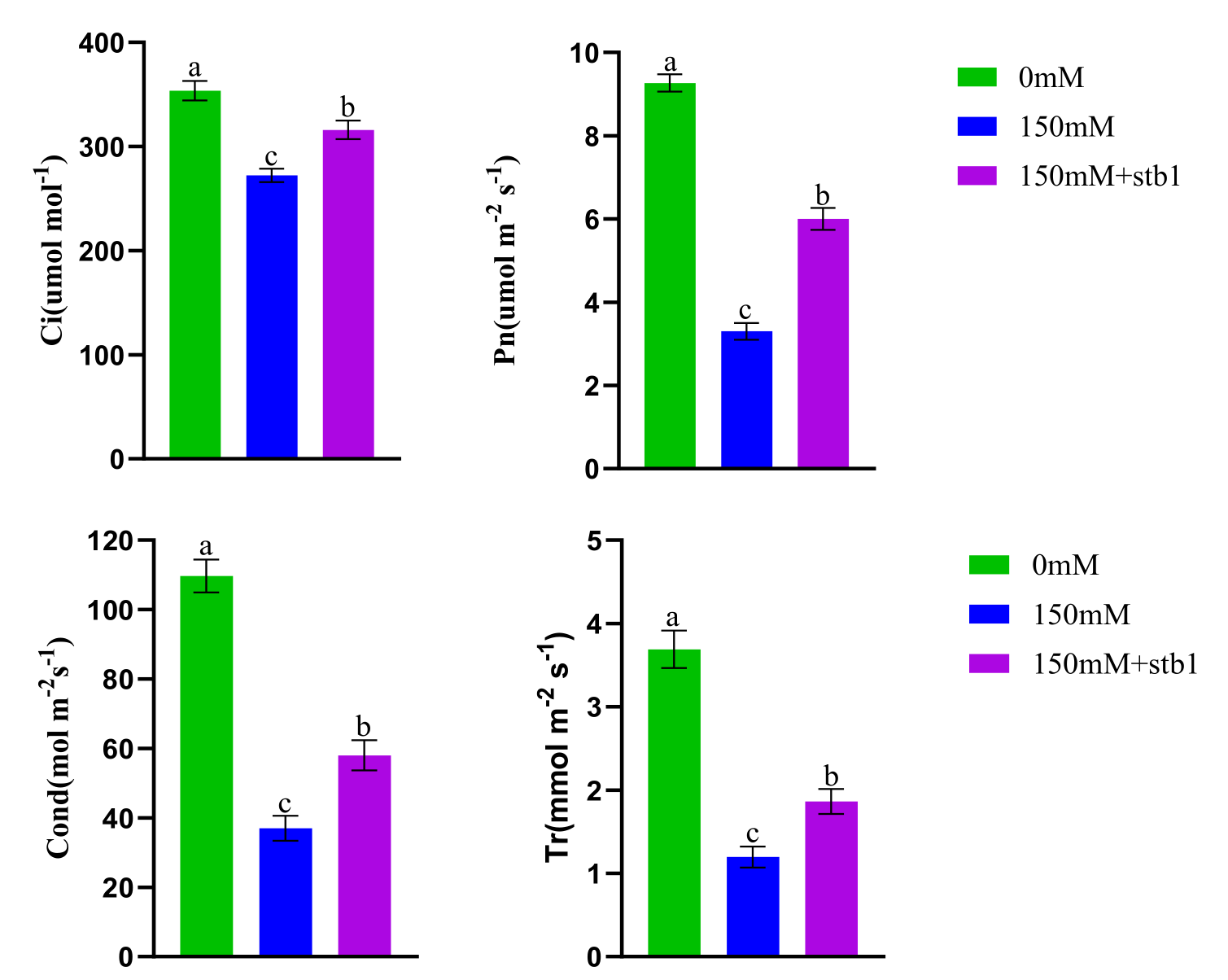

**Supplementary Fig 5.** Changes in leaf gas exchange parameters, including intercellular CO₂ concentration (Ci), net photosynthetic rate (Pn), stomatal conductance (Cond), and transpiration rate (Tr), under different treatments. Different lowercase letters indicate significant differences (P < 0.05).

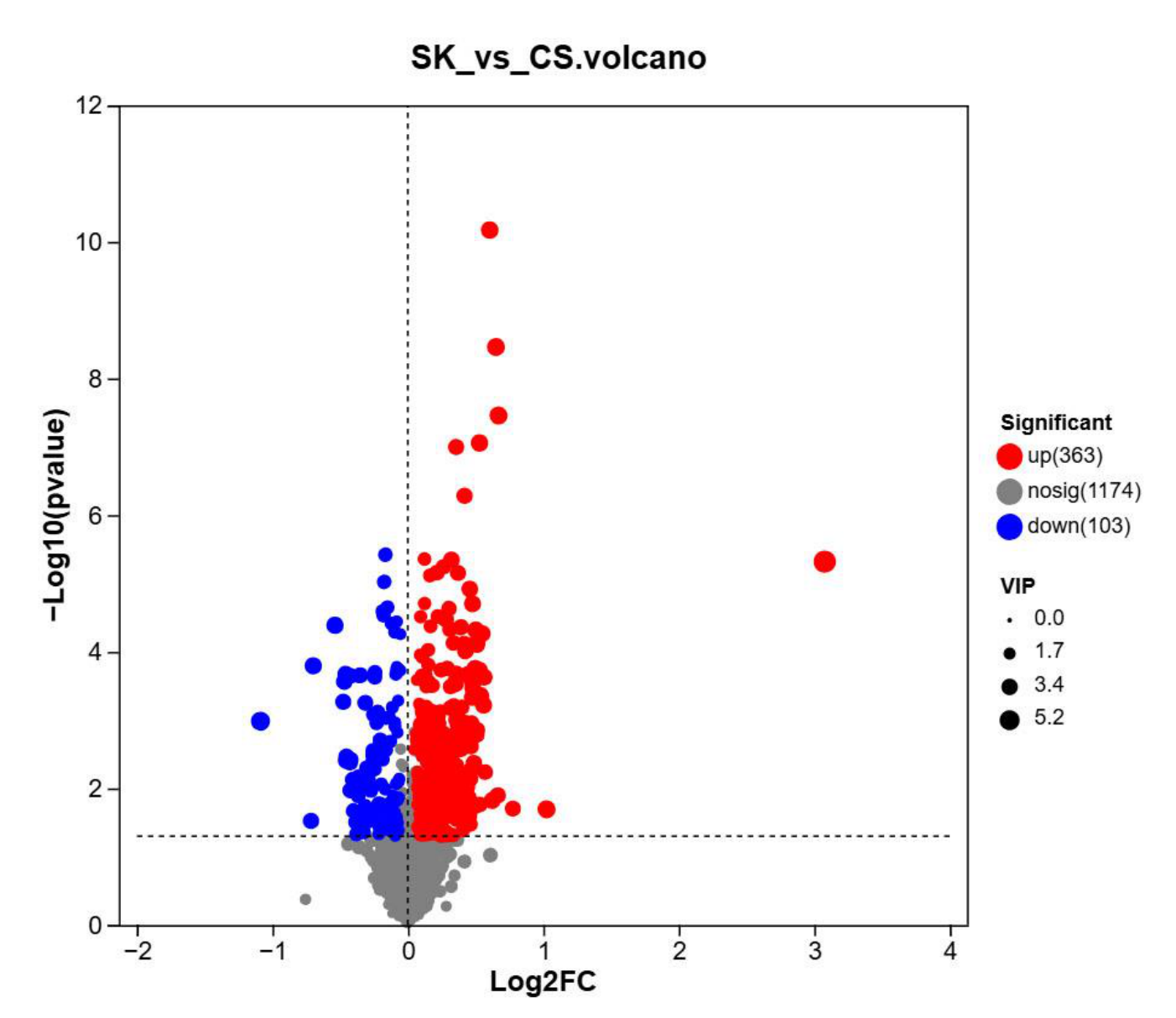

**Supplementary Fig 6.** Volcano plot of differential metabolites in grapevine plants (SK vs CS). SK: salt stress + stb1 treatment; CS: sole salt stress treatment. The x-axis represents log₂ (fold change), and the y-axis represents −log₁₀ (p-value). Red dots: significantly upregulated metabolites; blue dots: significantly downregulated metabolites; gray dots: non-significant metabolites. The size of each dot corresponds to the VIP value.

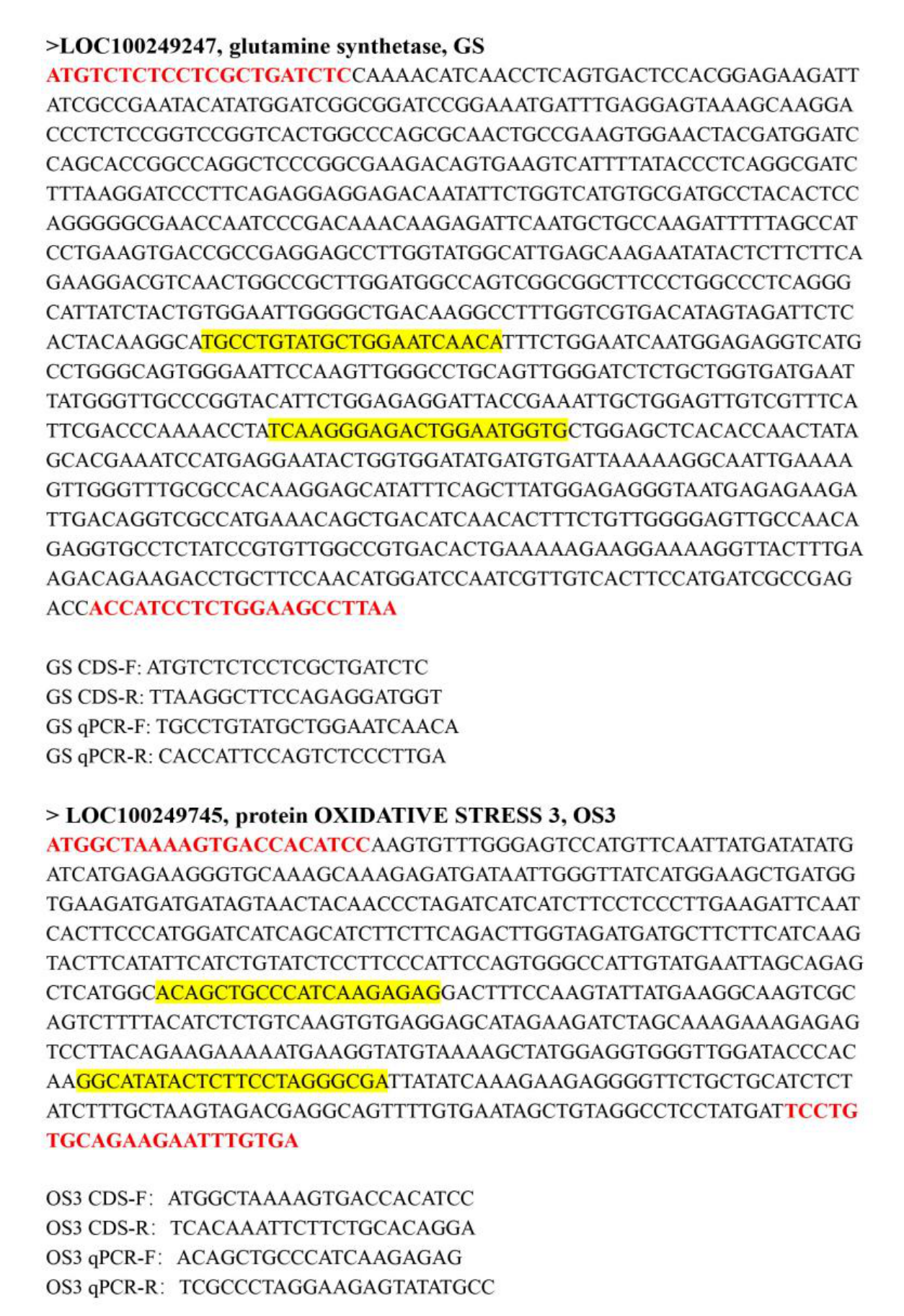

**Supplementary Fig 7.** The coding sequences of GS and OS3 and their corresponding primer pairs.
